# A yield condition selects the expansion speed of microbial colonies

**DOI:** 10.64898/2026.12.03.770907

**Authors:** Gabriele Manganelli, Katie Randolph, Sotoodeh Rassouli, Sarah Hormozi, Andrea Giometto

## Abstract

Microbial growth on surfaces is ubiquitous, from soils to host tissues and medical devices, and the expansion speed of surface-attached communities shapes their ability to colonize new territory and escape depleting nutrients. Many species lack cell motility, so their expansion is driven entirely by the accumulation and redistribution of biomass. How the mechanical properties of the colony material shape this process has remained unclear, because colonies are living materials whose flow behavior and growth kinetics are difficult to disentangle. Here we treat the colony as a thin film of a yield-stress fluid, using a constitutive law measured in the companion paper, and couple it to nutrient-limited growth. Analyzing the resulting traveling-wave problem, we show that the width of the advancing front is set by a yield condition rather than by a viscous balance: the parameters governing how the yielded material deforms drop out of the expansion speed, which depends instead on those setting the yield condition, together with the growth rate. Nutrient limitation enters as a correction to the effective growth rate. Three-dimensional simulations of colonies on finite plates in the companion paper recover the predicted mechanical exponents; their weaker dependence on growth traits reflects transient dynamics absent from the steady-state theory. Together, these results define a quantitative fitness landscape over rheological and growth traits, in which the evolved reduction in yield stress reported in the companion paper more than compensates for lower growth rate and volumetric yield, suggesting that colony mechanics may be an underappreciated target of natural selection.

## Introduction

A large fraction of microbial life on Earth exists not as isolated individuals but as dense surface-attached collectives, like colonies and biofilms [1, 2]. The speed at which such communities expand shapes their ability to colonize new territory, compete with other species, and respond to changing conditions [3, 4]. In pathogenic contexts, biofilm expansion on host tissues and implants is a key step in infection establishment and persistence [5]. Understanding what governs the rate of surface colonization therefore connects fundamental questions in microbial ecology to problems of direct clinical relevance.

Beyond their ecological and medical significance, microbial colonies represent a remarkable class of adaptive living materials whose mechanical and self-replication properties are simultaneously functional and evolvable. Unlike conventional soft materials, whose constitutive behavior is fixed by chemistry and processing, a microbial colony is a living material whose properties are encoded in the genome and subject to natural selection. Mutations affecting the composition and cross-linking of the extracellular matrix, adhesion to the substrate, cell shape, or the secretion of biosurfactants can all alter the macroscopic mechanical response of the colony; others alter the reproductive rate of cells instead. The colony is therefore a system in which material properties and self-replication kinetics can coevolve, and quantifying the fitness consequences of changes in either class of traits requires a framework that integrates both. This places microbial colonies at the intersection of soft-matter physics and evolutionary microbiology, as model systems for asking how selection acts on the mechanical properties of a living material.

Theoretical approaches to colony expansion have followed two broad strategies. The first describes the colony as a continuum. Early models in this class treated colonies as quasi-two-dimensional films of an active living fluid, coupling biomass redistribution to nutrient consumption and growth, and obtained analytical predictions for expansion velocity and front morphology that revealed how mechanically driven growth shapes the colony perimeter [6] and how physical interactions at the colony front reduce the efficacy of natural selection on growth rate [7]; extensions of this active fluid approach to full three-dimensional geometries further showed that growing colonies develop morphological instabilities and roughen during expansion [8]. Other continuum models exploit the fact that colonies spread much faster laterally than they grow vertically, so that their aspect ratio remains small throughout expansion; this observation motivates the use of thin-film lubrication theory to reduce the full three-dimensional problem to equations defined on the substrate plane [9]. Lubrication formulations showed that osmotic pressure gradients generated by the secretion of extracellular polymeric substances drive lateral biofilm spreading, and that such models quantitatively reproduce the early expansion dynamics and the transition from vertical swelling to horizontal expansion observed in *Bacillus subtilis* biofilms [10]. Further work in this framework showed that strong cell-substrate adhesion modifies colony spreading dynamics and can be incorporated into gradient-dynamics formulations [11]. Together, these continuum approaches have yielded important mechanistic insights. However, they have typically either prescribed a Newtonian constitutive law while ignoring the full non-Newtonian rheology of the colony material, or have focused on geometries in which the colony is treated as a two-dimensional object without accounting for how the three-dimensional constitutive behavior of the colony material couples to front propagation.

The geometry of the colony in three dimensions turns out to be far from a detail. Recent experiments and models have established that the contact angle at the biofilm edge is a key determinant of expansion dynamics by controlling the thickness of the growing region at the colony periphery and, through this geometric coupling, determining the horizontal range expansion rate more strongly than the cellular doubling time alone [12]. The vertical growth dynamics of the colony, which set this contact angle, are themselves governed by a diffusion-uptake balance that has been characterized across diverse organisms and captured by both heuristic interface models [13] and active fluid frameworks [14]. These findings underscore that a mechanistic understanding of colony expansion requires treating the colony as a three-dimensional object whose shape and material properties jointly determine its fitness.

The second broad strategy resolves the colony at the level of single cells, using agent-based models in which cells are tracked explicitly. Three-dimensional agent-based models of this kind have established that radial colony expansion is governed by mechanical constraints [15]. Vertical colony expansion, by contrast, is limited by nutrient penetration from the agar, with the thickness of the growth zone near the substrate controlling the vertical ascent rate [15, 16]. Extensions of these models that incorporate multiple metabolites, oxygen depletion, and anaerobic metabolism have further revealed that the colony interior undergoes progressive starvation and cell death even as radial expansion continues linearly [16]. However, agent-based approaches face inherent limitations when the goal is to connect macroscopic mechanical behavior to colony expansion dynamics at the continuum level. Simulating populations large enough to resolve a steadily propagating front and the mechanism by which its speed is selected remains computationally prohibitive, and the dependence of outcomes on parameters is analytically inaccessible. These frameworks are also poorly suited to deriving closed-form scaling laws revealing how mechanical or metabolic traits contribute to expansion speed. Incorporating the thin fluid film that wets the agar surface ahead of and beneath the colony is additionally challenging in agent-based models, where a continuum fluid and a discrete cell population must be coupled explicitly [15].

Crucially, the connection between single-cell traits and colony expansion speed runs through the colony’s macroscopic constitutive behavior. Cell shape, adhesion, extracellular matrix composition, and biosurfactant secretion all contribute to the effective mechanical response of the colony, yet populations with very different microscopic compositions can share the same continuum rheology. Because expansion speed depends on this macroscopic response rather than on which cellular traits produced it, the colony’s constitutive law and its parameters define a natural space over which to map the fitness consequences of evolutionary change, making them the appropriate descriptors of both the colony’s mechanical state and the targets of natural selection during surface colonization.

Here we develop a continuum framework tailored to budding yeast colonies, treating the colony as a thin film of a viscoplastic fluid whose rheology is described by an experimentally measured constitutive law, and coupling this mechanical description to nutrient transport and growth through a lubrication model validated against experiments in the companion paper [17]. We show that colony expansion is jointly controlled by mechanics and growth: the front speed is selected by a mechanically determined invasion wave whose width is set by the colony’s constitutive behavior, and the interplay between biomass transport and nutrient supply produces corrections to the purely mechanical picture that depend on the rheological regime. We show that the resulting equations admit traveling-wave solutions, and we analyze these to understand how growth and mechanics combine to select an expansion speed, deriving closed-form scaling laws that quantify how that speed depends on rheological and metabolic parameters. These scaling predictions define a quantitative fitness landscape over the space of rheological and cell-growth traits. We apply this landscape to the evolution experiment reported in the companion manuscript, in which yeast colonies were selected for faster expansion. A clone isolated from one of the evolved populations had a lower yield stress than its ancestor, together with a lower growth rate and volumetric yield. We show that mechanical adaptation can dominate reproductive adaptation, suggesting that the rheological properties of microbial colonies are a key, and perhaps underappreciated, target of natural selection.

## Results

Yeast colonies are yield-stress fluids: their rheology is well described (Fig. 1A) by a Herschel–Bulkley constitutive relation [18, 19], as we show in the companion manuscript,

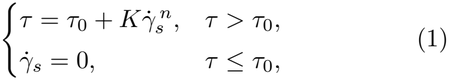

where *τ* is the shear stress, *τ*_0_ is the yield stress, *K* is the consistency index, 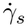 is the shear rate and *n <* 1 is the flow index describing their shear thinning behavior (Tables 1–2).^1^ The companion manuscript provides a detailed rheological characterization and experimentally validates a thin-film description (SI) in which colony height grows at a rate set by the glucose concentration at the agar surface, with glucose resolved in three dimensions within the agar. Here, for analytical tractability, we describe glucose by a single field *c*(**x**, *t*) defined on the same horizontal domain as *h* (see below), so that the height evolves as

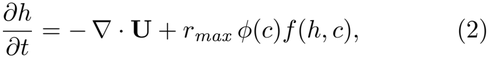

where ∇ denotes gradients along the substrate, the transport flux 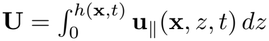 is the velocity component parallel to the substrate integrated along the vertical direction (Fig. 1B–C), *r*_*max*_ is the maximal growth rate, and ϕ (*c*) = *c/*(*c* + *k*_*M*_ ) is a saturating function describing how growth depends on the concentration of glucose (here, via Monod growth kinetics with half-saturation constant *k*_*M*_ ). We further make the simplifying assumption that the growth term *f* (*h, c*) is equal to *h*; the companion manuscript considers a saturating generalization.

**Table 1.** Dimensional parameter values.

| Parameter | Value | Reference |
|---|---|---|
| *r<sub>max</sub>* | 0.4 h<sup>−1</sup> | [7] |
| *k<sub>M</sub>* | 2 · 10<sup>−5</sup> g glucose/mL | [23] |
| *Y* | 1500 mm<sup>3</sup>/(g glucose) | Measured |
| *D* | 5.77 · 10<sup>−6</sup> cm<sup>2</sup>/s | [24] |
| *c*<sub>∞</sub> | 0.02 g glucose / mL | Measured |
| *ρ* | 1 g/cm<sup>3</sup> | Assumed equal to water |
| *g* | 9.81 m/s<sup>2</sup> | Standard value |
| *γ* | 0.072 N/m | Assumed equal to water |
| *K* | 27 Pa s<sup>*n*</sup> | Measured |
| *τ*<sub>0</sub> | 3.2 Pa | Measured |
| *β* | 0.001 mm | See text |
| *h<sub>gel</sub>* | 3.45 mm | Reference value |

**Table 2.**
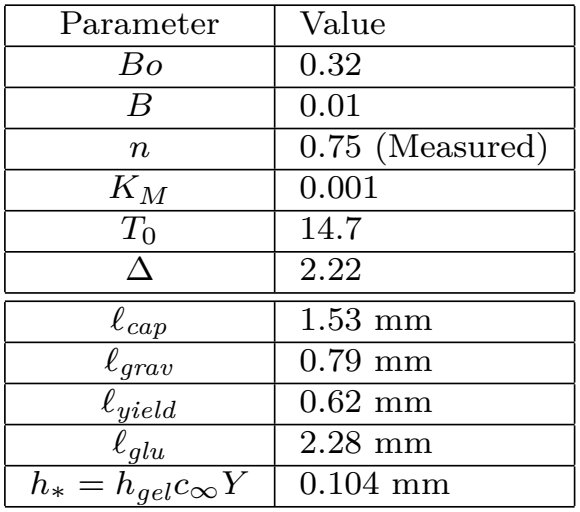
Nondimensional parameter combinations and characteristic length scales based on values reported in the previous table.

| Parameter | Value |
|---|---|
| *Bo* | 0.32 |
| *B* | 0.01 |
| *n* | 0.75 (Measured) |
| *K<sub>M</sub>* | 0.001 |
| *T*<sub>0</sub> | 14.7 |
| Δ | 2.22 |
| ℓ<sub>*cap*</sub> | 1.53 mm |
| ℓ<sub>*grav*</sub> | 0.79 mm |
| ℓ<sub>*yield*</sub> | 0.62 mm |
| ℓ<sub>*glu*</sub> | 2.28 mm |
| *h*<sub>\*</sub> = *h<sub>gel</sub>c*<sub>∞</sub>*Y* | 0.104 mm |

**Fig. 1.**
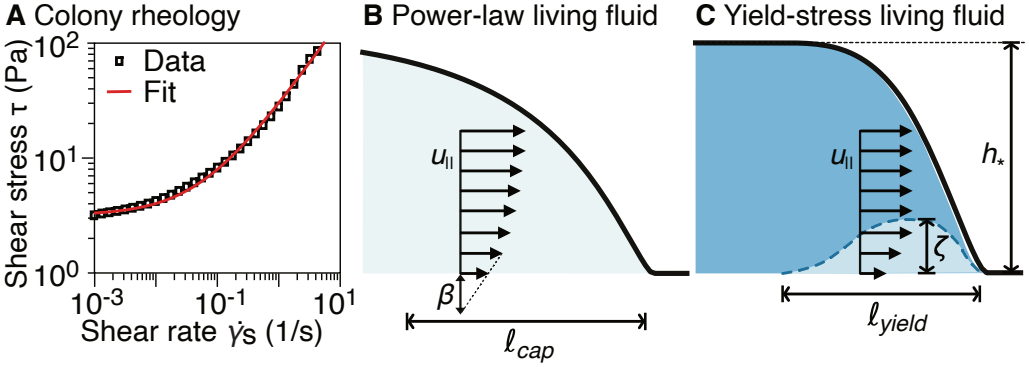
A. Yeast colonies are yield-stress fluids. Flow curves show measured shear stress as a function of applied shear rate. Solid curves represent the best fit to the Herschel–Bulkley model (Eq. 1). B–C. Cross-sectional schematic of a microbial colony expanding on an agar substrate, comparing the two rheological regimes studied in this work. (*B*) Power-law living fluid (*τ*_0_ = 0): the colony spreads across a broad capillary front of width *l*_*cap*_, with a depth-varying velocity profile *u* _*∥*_ that increases monotonically from the substrate to the free surface. The slip length *β* corresponds to the effective distance below the substrate at which the extrapolated velocity profile would vanish. (*C*) Yield-stress living fluid (*τ*_0_ *>* 0): the front narrows to *l*_*yield*_ *≪l*_*cap*_. The colony interior is divided into a *plug* region (dark shaded), whose velocity is, to leading order, uniform across its depth, and a thin *yielded* (shearing) layer near the substrate where stresses exceed the yield stress *τ*_0_. The dashed line marks the yield surface, at height *ζ* above the substrate, below which the material yields; the light shaded region highlights the yielded zone. Horizontal arrows indicate the depth-resolved velocity profile *u* _∥_ in each case: graded for the power-law fluid, uniform in the plug and sharply decreasing in the yielded layer for the yield-stress fluid.

The rheology described by Eq. (1) and the boundary conditions at the agar/colony and colony/air interfaces enter Eq. (2) through the flux term

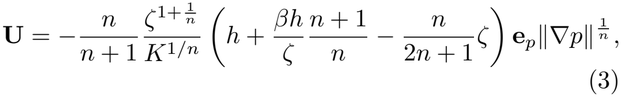

where **e**_*p*_ = ∇*p*/∥∇*p*∥ is the unit vector in the direction of increasing pressure, the pressure field *p* = − *γ* ∇^2^*h*+*ρgh* accounts for surface tension and hydrostatic contributions^2^, and *β* is a slip length describing relative motion between the colony and the agar surface (Fig. 1B and SI). The flux depends on the colony height *h* and on

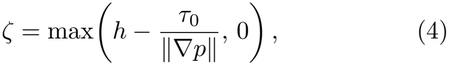

the thickness of the yielded region within the colony (light blue in Fig. 1B–C). When the basal shear stress is large (*h*∥∇*p*∥ ≫ *τ*_0_), nearly the entire colony thickness is yielded (*ζ ≃ h*). When the basal shear stress is just above *τ*_0_, only a thin basal layer shears. To leading order, the overlying material moves as an unsheared plug, with its speed set by flow in the basal layer and slip at the substrate. Eq. (3) expresses that colony expansion is driven by pressure gradients: material flows in the direction of decreasing pressure, at a speed that scales as a power law in the gradient magnitude with a prefactor set by the yielded thickness of the colony. Notably, when the stress at the substrate is below the yield stress, giving *ζ* = 0, the mobility vanishes and the colony does not flow. Spreading therefore requires the formation of a yielded layer adjacent to the substrate. In the Newtonian limit (*τ*_0_ = 0, *n* = 1, where *K* is the viscosity *µ*), Eq. (3) reduces to the classical lubrication flux 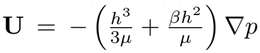, recovering the standard thin-film flow with slip [9]. For gravity- and surface-tension driven flow, Eq. (3) reduces to previous descriptions of non-living materials such as lava domes and Carbopol droplets [20, 21]. In all these limits, the replication term in Eq. (2) leads to dynamics that differ from previous descriptions of inanimate matter.

Eq. (2) is complemented by the dynamics of glucose, the limiting nutrient in our experiments. In the companion manuscript, glucose diffuses through the gel beneath the colony and is taken up at the gel-colony interface at a rate proportional to the growth term in Eq. (2). Here, for analytical tractability, we represent glucose by its depth-averaged concentration *c*, defined on the same horizontal domain as *h*. Averaging the three-dimensional diffusion equation converts interfacial uptake into a sink proportional to the local colony height, but leaves the uptake rate dependent on the glucose concentration at the gel surface. We close the equation by evaluating the Monod factor at the depth average instead (SI). This approximation is expected to improve for shallower gels and may overestimate uptake where the surface is depleted relative to the depth average. The resulting equation is

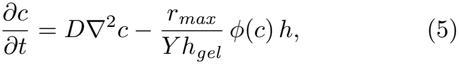

where *D* is the glucose diffusivity in the gel, *h*_*gel*_ its thickness, and *Y* the volumetric yield on glucose [22].

### Traveling-wave fronts link material properties and growth traits to expansion speed

To determine how material and growth parameters control colony expansion, we analyze steadily propagating fronts of Eqs. (2) and (5) in one spatial dimension. Traveling waves are the natural object here: they are the long-time attractor of the dynamics on an unbounded domain, and because their speed is selected rather than imposed, they isolate the question of how growth and transport combine to set it. The reduction to one spatial dimension is correspondingly a device for tractability rather than a claim about geometry. This description applies directly to linearly inoculated colonies, and also to radially expanding colonies in the limit of large radii, where the curvature of the colony perimeter becomes negligible. In both cases it is a long-time limit: for realistic colonies, the front’s approach to constant-speed propagation takes considerably longer than a laboratory experiment (see Discussion). This reduction to a single spatial coordinate (derived in the SI) yields two fields defined along a line, the colony thickness *h* and the glucose concentration *c*, and tractable scaling predictions that we validate against full numerical solutions across wide parameter ranges. The resulting one-dimensional equations are

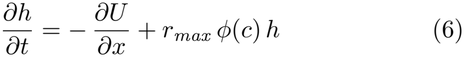

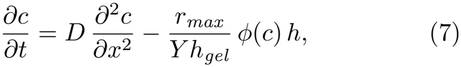

with *U* and *ζ* given by Eqs. (3)–(4) with *p*_*x*_ = *∂p/∂x* replacing ∇*p*. These equations admit traveling-wave solutions in which the colony shape and nutrient profile become stationary in a frame moving at constant velocity *v* selected by the dynamics. In the traveling frame *ξ* = *x −vt*, with the colony front placed at *ξ* = 0, they reduce to the coupled ODEs

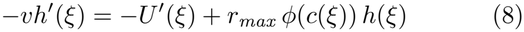

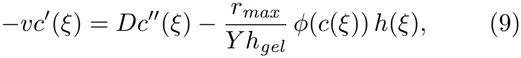

where the symbols ^*′*^ and ^*′ ′*^ denote the first and second order derivatives with respect to *ξ*.

### Rheology-independent constraints

In Eqs. (6)–(9), biomass production and nutrient consumption are strictly coupled: glucose taken up from the substrate is converted into new biomass with a fixed yield. This coupling implies conservation of total material (biomass plus yield-scaled nutrient). For a steadily propagating front, conservation (SI) requires that the region left behind the front approaches a constant colony thickness *h*_*\**_ (Fig. 1) determined solely by the amount of nutrient available ahead of it,

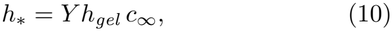

where *c*_*∞*_ is the glucose concentration at *x* = + *∞*. Thus the interior colony height in the traveling-front regime is set by nutrient availability and volumetric yield on glucose, rather than by mechanical parameters.

In the co-moving frame the profile is stationary, so the biomass equation reduces to a balance between advection and growth at every point. Integrating Eq. (8) across the full profile gives:

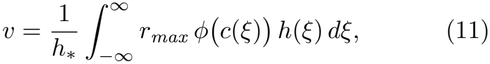

an exact result that holds for any traveling-wave solution, regardless of the constitutive law. Importantly, however, this does *not* mean that mechanics is irrelevant for speed selection: rheology and boundary conditions enter through the traveling-wave profile *h*(*ξ*), which affects *c*(*ξ*), both appearing inside the integral in Eq. (11). Different flux laws *U* generate different rim shapes and different extents of the active growth zone, which affect the selected speed. Eq. (11) correctly reproduces the speed of traveling waves in all numerical simulations performed (gray crosses in Figs. 2–5).

**Fig. 2.**
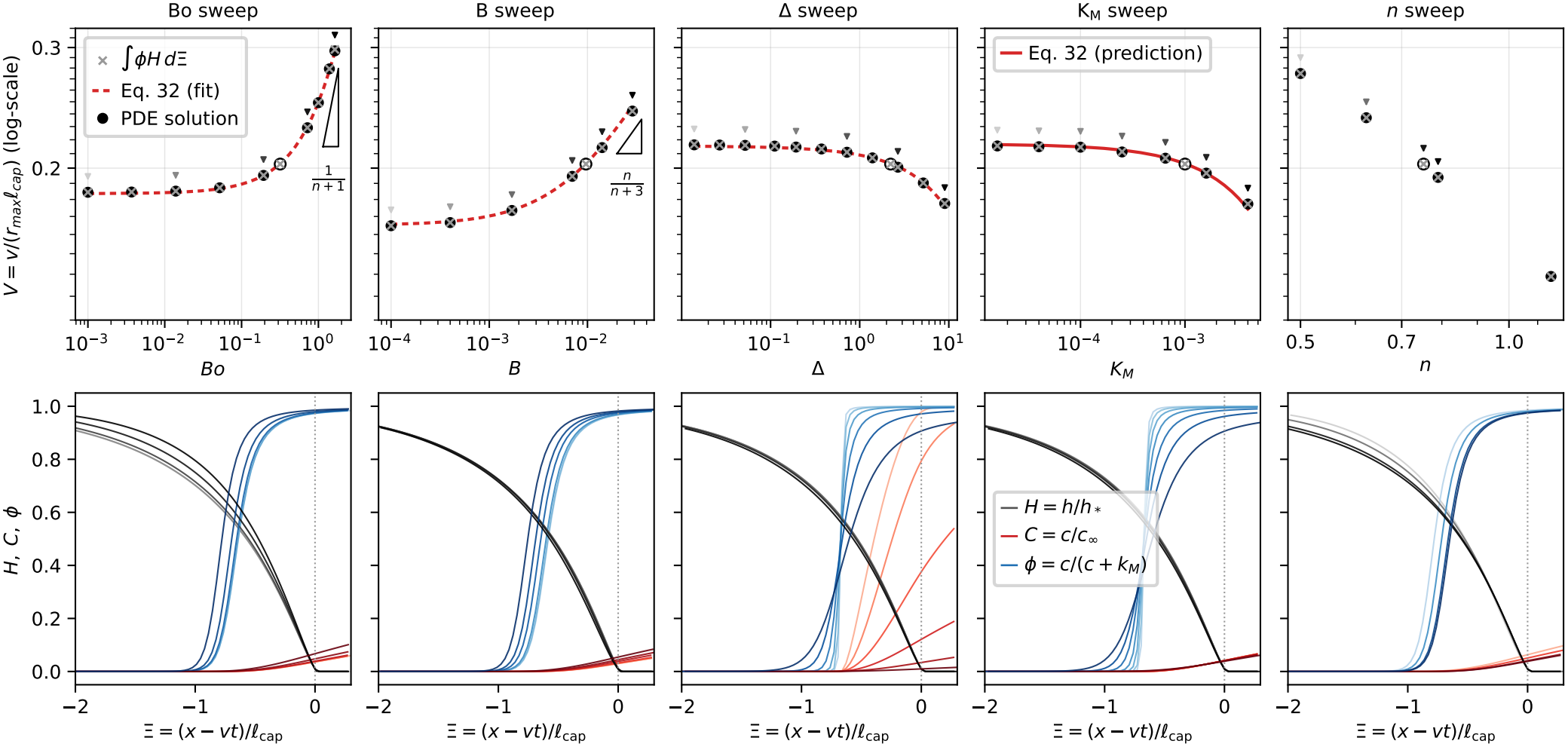
Velocity dependence on nondimensional quantities for *τ*_0_ = 0 (power-law colonies). (*Top*) Nondimensional front speed *V* as a function of *Bo, B*, Δ, *K*_*M*_, and *n*. Black circles: PDE solutions. Red curves: best-fit of Eq. (32) (first three panels, dashed) and prediction of Eq. (32) (*K*_*M*_ panel, solid) using the fitted parameters. No prediction is provided for the *n* sweep, because scaling analysis cannot predict velocity dependence on the nondimensional parameter *n* (see text). Gray crosses: ∫ *ϕH d*Ξ, the exact traveling-wave speed identity Eq. (11). Open circles mark the reference parameter values. Small triangles mark data points for which profiles are plotted in the bottom row, with the corresponding *H* curve color. Triangles indicate the predicted asymptotic scaling exponents 1*/*(*n* + 1) (*Bo* sweep) and *n/*(*n* + 3) (*B* sweep). (*Bottom*) Corresponding traveling-wave profiles of the normalized colony height *H*, glucose concentration *C*, and Monod factor *ϕ* as functions of the co-moving coordinate Ξ = (*x* − *vt*)*/ℓ*_*cap*_ at the colony front. Colors from light to dark indicate increasing values of the swept parameter. The vertical dotted line marks the colony front at Ξ = 0.

### Rheology sets the transport flux and interacts with growth to select the front speed

Eq. (2) shows that expansion is controlled by biomass transport. Growth fixes how much biomass is produced, but redistribution of that biomass occurs only through the lateral flux **U** (Eq. 3). Rheology therefore acts by setting the mobility that converts pressure gradients into material motion and, through the resulting front profiles *h*(*ξ*) and *c*(*ξ*), selects the speed alongside growth parameters.

Scaling analysis helps identify the natural length scales and dimensionless groups governing front propagation [25]. Mass conservation fixes the characteristic colony height *h*_*\**_ (Eq. 10), *c*_*∞*_ defines a characteristic glucose concentration, and we rescale time by the growth rate, *T* = *r*_*max*_*t*. Once the height, nutrient, and temporal scales are fixed in this way, the governing equations reveal two independent horizontal length scales (SI). The first is an outer nutrient-diffusion length

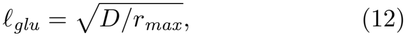

which characterizes how far glucose diffuses ahead of the front over a growth timescale. The second is a mechanical spreading length *l*_*m*_, obtained by balancing local growth against flux divergence in the height equation. The precise form of *l*_*m*_ depends on which mechanical stress drives the front. In the capillary-dominated, fully yielded limit with negligible slip (made precise below through the slip number *B* = *β/h*_*\**_), for example, one finds

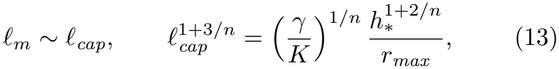

whereas other regimes lead to different mechanical lengths, as discussed below. This suggests that front structure is controlled by the competition between a mechanically selected spreading length and the nutrient diffusion length. Using *ℓ*_*cap*_ as a reference scale, this leads to the nondimensional groups

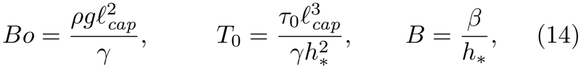

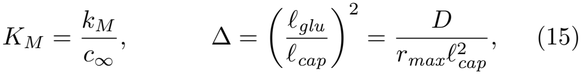

alongside the nondimensional flow index *n*. The Bond number *Bo* compares the hydrostatic pressure to the capillary pressure at the front: small *Bo* means the colony rim is shaped by capillarity, while large *Bo* means gravity contributes significantly to driving lateral spreading. The diffusion number Δ compares nutrient diffusion to the capillary spreading lengths. The slip number *B* measures substrate friction: *B ≪*1 indicates shear-dominated motion, while *B≫*1 corresponds to lubrication-dominated sliding. Finally, the yield-capillary number *T*_0_ compares the yield stress to the capillary-driven basal shear stress 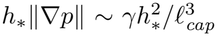, and therefore controls whether the colony flows throughout its depth or advances primarily by plug motion.

These groups integrate the effect of growth- or nutrient-related (*r*_*max*_, *k*_*M*_, *Y, D*) and mechanical parameters (*γ, K, τ*_0_, *n, β*), and determine how both influence expansion. With these scalings, the colony expansion speed takes the form

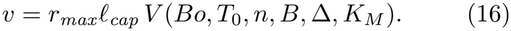

The dimensional prefactor^3^

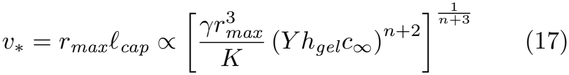

sets a baseline velocity that accounts for the dominant scaling in the *Bo≪* 1, *B ≪*1, *T*_0_ ≪1, Δ ≪1 and *K*_*M*_ *≪*1 (capillarity-dominated) regime, while the nondimensional velocity *V* encodes how different physical processes modify it.

Using experimentally measured parameters (Tables 1– 2), we find *Bo ≈*0.3, *T*_0_ *≈*15, *n ≈*0.75, Δ*≈* 2 and *K*_*M*_ *≈*10^*−*3^. The corresponding length scales are *l*_*cap*_ *≈*1.5 mm and *l*_*glu*_ *≈*2.3 mm, and the interior colony thickness predicted by Eq. (10) is *h*_*\**_ *≈*100 *µ*m. These estimates show that colonies operate in a regime where capillarity dominates gravity (*Bo <* 1), nutrient diffusion is comparable to spreading (Δ*∼*1), and the yield stress is significant (*T*_0_ ≫1). The slip number *B* is challenging to measure experimentally, but numerical integrations and scaling analysis in the experimentally relevant regime show that the velocity depends very weakly on this parameter, as discussed below. Thus, realistic colonies are neither purely viscous nor purely nutrient-limited, but lie in an intermediate regime where mechanics and metabolism interact.

### Fully yielded (power-law) colonies

We first consider the limit *τ*_0_ = 0 (hence *T*_0_ = 0), in which the colony behaves as a fully yielded power-law fluid (Fig. 1B). In this regime the plug disappears and deformation occurs across the entire depth (i.e., *ζ* = *h*). The front speed scales as *v ∼r*_*max*_ *l*_*m*_, where *l*_*m*_ is the mechanically selected spreading length.

Two distinct effects determine *ℓ*_*m*_. First, gravity modifies the pressure gradient driving the front. At the scaling level,

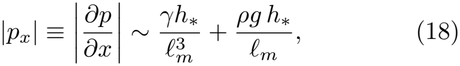

so that capillarity dominates when *Bo* ≪ 1, while hydrostatic stresses dominate when *Bo* ≫ 1. Second, slip modifies the mobility prefactor multiplying the flux. For a fully yielded power-law fluid, the depth-integrated flux can therefore be written schematically as

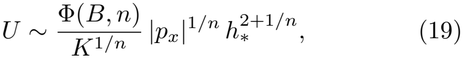

where the mobility factor Φ(*B, n*) *→ n/*(2*n*+1) for *B* ≪ 1, the coefficient of the fully yielded no-slip flux, and Φ *∝ B* for *B* ≫ 1. Balancing flux divergence against growth (SI), *U/ℓ*_*m*_ *∼ r*_*max*_*h*_*\**_, gives

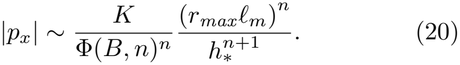

These relations immediately recover the relevant asymptotic limits. In the capillary regime (*Bo* ≪ 1) with negligible slip (*B* ≪ 1), Eq. (18) reduces to 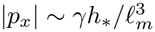, giving *ℓ*_*m*_ *∼ ℓ*_*cap*_ (Eq. 13). When gravity dominates (*Bo* ≫ 1) but slip remains negligible, |*p*_*x*_| *∼ ρgh*_*\**_*/ ℓ*_*m*_, which gives

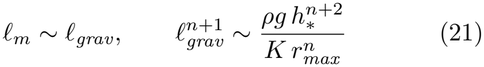

so that

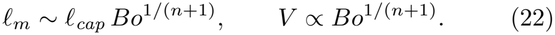

Finally, in the capillary regime with strong slip (*Bo* ≪ 1, *B* ≫ 1), Φ(*B, n*) *∝ B*, giving

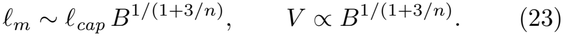

Thus *Bo* enters by modifying the stress scale driving the front, whereas *B* enters by modifying the mobility with which that stress is converted into flux. These asymptotic scalings are indicated by triangles with the corresponding slopes in Fig. 2. The case (*Bo, B* ≫ 1) can be computed similarly.

Fig. 2 additionally reports how the nondimensional speed *V* depends on the flow index *n*, at fixed *Bo, B*, Δ, and *K*_*M*_ . Unlike these other groups, *n* enters the governing equations as an already-dimensionless parameter, so scaling arguments of the kind used above — which fix the exponents on *Bo* and *B* by balancing terms in a dimensional equation — place no constraint on how *V* depends on *n*.

#### Nutrient-limited correction

Eq. (11) shows that nutrient limitation could affect the front speed both by changing the local growth factor *ϕ*(*c*) and by modifying the height profile *h*(*ξ*) that weights growth in the integral. Numerical simulations (Fig. 2) indicate, however, that *h*(*ξ*) is only weakly affected by variations in Δ and *K*_*M*_, whereas *ϕ*(*c*) changes substantially. We therefore treat the front shape as primarily mechanically determined, and capture nutrient effects through an effective renormalization of the growth rate.

To do so, we introduce an effective Monod factor *ϕ*_*eff*_ using the nutrient gradient |*dc/dξ* |as a weighting function over the active region of the front. We therefore define

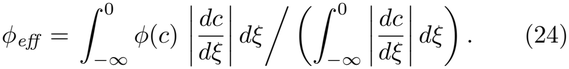

Since *c*(*ξ*) decreases monotonically from *c*_0_ ≡ *c*(0) at the colony edge to 0 deep in the interior, a change of variables from *ξ* to *c* gives

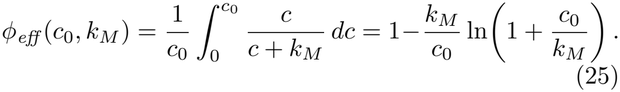

Nutrient limitation reduces the effective growth rate from *r*_*max*_ to *r*_*max*_*ϕ*_*eff*_, shifting the flux–growth balance and therefore *l*_*m*_ accordingly. Because the *r*_*max*_ dependence of *v* differs between regimes 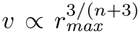 in the capillary and slip regimes, and 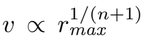 in the gravity regime) the exponent on *ϕ*_*eff*_ also differs. Replacing *r*_*max*_ by *r*_*max*_*ϕ*_*eff*_ in the appropriate scaling for each regime yields the corrected front speed

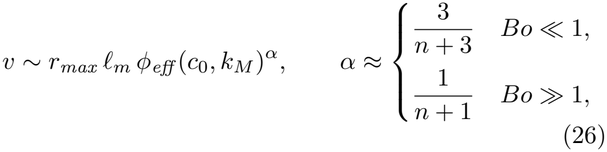

with a smooth crossover between the two limits near *Bo*_*c*_*∼* 1. The front-edge concentration *c*_0_ is obtained from a diffusive–uptake closure as follows. Inside the colony, glucose decreases from *c*_0_ at the front over a lateral length scale *l*_*glu,in*_, so that the diffusive flux carried from the front into the colony interior scales as *Dc*_0_*/l* _*glu,in*_. Balancing this against the uptake integrated over the same region, *l*_*glu,in*_ (*r*_*max*_*/Y h*_*gel*_) *ϕ* (*c*_0_) *C*_*h*_*h*_*\**_, where *C*_*h*_ = *O*(1) corrects for the tapered colony profile near the front, gives

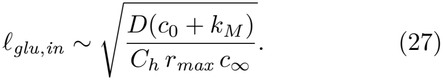

Matching the interior diffusive flux to the flux arriving at the leading edge then yields the self-consistent condition

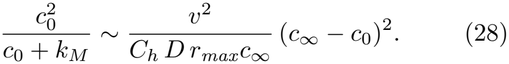

Eq. (28) closes the nutrient correction by relating the front-edge glucose concentration to the front speed.

#### Dimensional scaling predictions

Substituting Eq. (13) into Eq. (26) gives the capillary-regime dimensional scaling

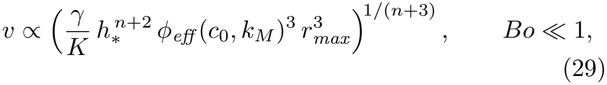

and substituting *l*_*grav*_ gives the gravity-dominated regime

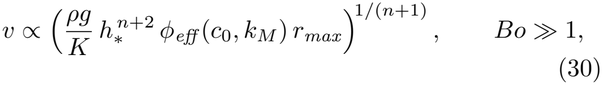

with a crossover near *Bo*_*c*_ *∼*1. For *n* = 0.75, the exponents on *h*_*\**_ are (*n* + 2)*/*(*n* + 3) ≈0.73 in the capillary regime and (*n* +2)*/*(*n* +1) ≈1.57 in the gravity regime, reflecting the stronger sensitivity of gravity-driven spreading to colony height. The asymptotic scalings Eqs. (29)–(30) make predictions for the dimensional front speed dependence on the dimensional parameters. We validate them by sweeping *r*_*max*_, *γ, K* and *Y* independently in numerical simulations (Fig. 3), with sweeps centered around a reference value characteristic of experimental yeast colonies, except for the choice of *τ*_0_ = 0. The governing equations depend on *γ* and *K* through two combinations: their ratio *γ/K*, which sets *l*_*cap*_, and *γ* alone, which enters *Bo*. In the limit *Bo*→ 0 only the ratio matters, but for *Bo >* 0 the two parameters play distinct roles that cannot be captured by *γ/K* alone. For *r*_*max*_ and *γ*, for which *Bo <* 1 throughout (*Bo* = 0.15–0.53), the simulated front speed stays close to the capillary-regime scalings 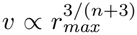 and *v ∝ γ*^1*/*(*n*+3)^. The dependence on *K* is somewhat steeper than the capillary prediction *v ∝ K*^*−*1*/*(*n*+3)^, lying between it and the gravity-regime scaling *v ∝ K*^*−*1*/*(*n*+1)^, consistent with the finite Bond number of these simulations. For the *Y* sweep, which simultaneously increases *h*_*\**_ = *Y h*_*gel*_ *c*_*∞*_ and 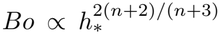, the simulated speed follows 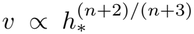 at small *Y* and steepens toward, without reaching, 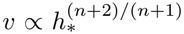 at large *Y*, consistent with the crossover between capillary- and gravity-dominated spreading near *Bo*_*c*_ *∼* 1. In all these sweeps the *ϕ*_*eff*_ correction is small, so the mechanical scalings capture the dominant parameter dependence; the remaining departures are reproduced by the interpolating prediction Eq. (32) introduced below.

**Fig. 3.**
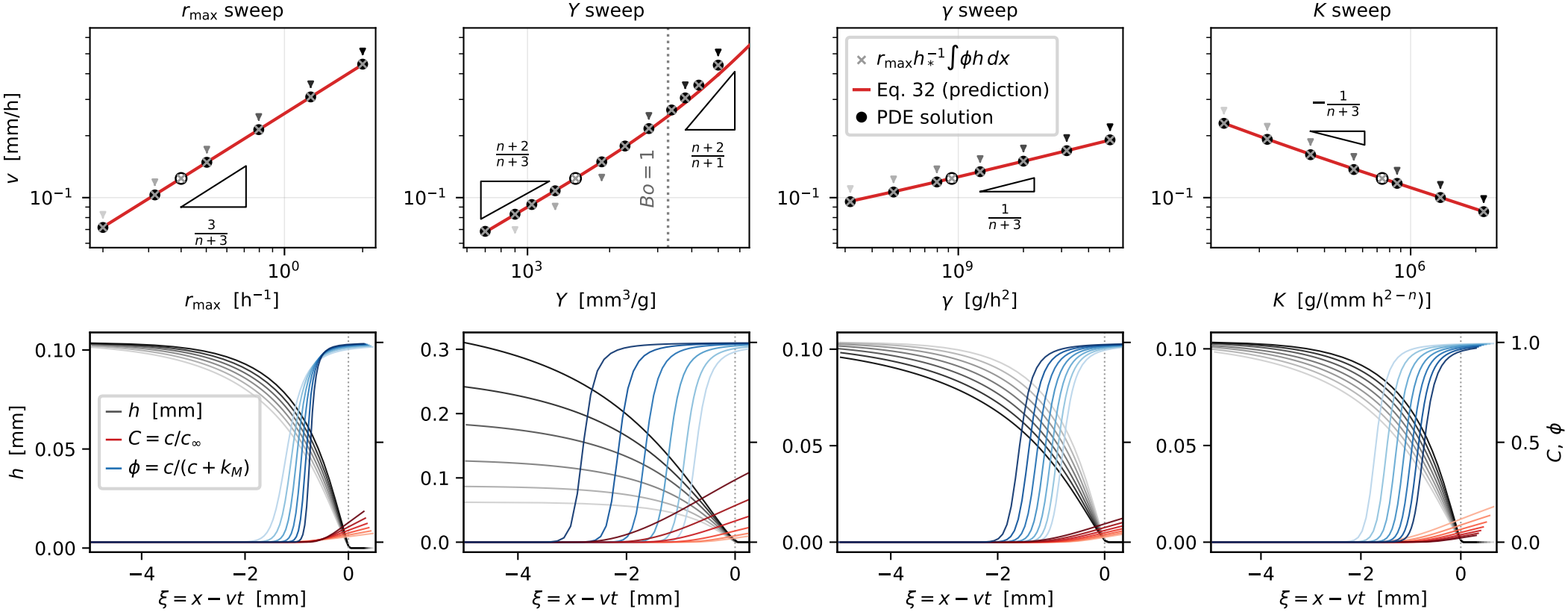
Velocity dependence on dimensional parameters for *τ*_0_ = 0 (power-law colonies). (*Top*) Dimensional front speed *v* as a function of *r*_*max*_, *Y, γ*, and *K*. Black circles: PDE solutions; red curve: prediction of Eq. (32) using the parameters fitted in the *Bo, B* and Δ sweeps; gray crosses: 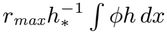, the exact traveling-wave speed identity Eq. (11). Open circles mark the reference parameter values. Small triangles mark data points for which profiles are plotted in the bottom row, with the corresponding *h* curve color. Larger triangles indicate the asymptotic scaling exponents given by Eqs. (29)–(30) with *ϕ*_*eff*_ set to 1 (mechanical scaling). (*Bottom*) Corresponding traveling-wave profiles of the colony height *h*, normalized glucose concentration *C*, and Monod factor *ϕ* as functions of the co-moving (dimensional) coordinate *ξ* = *x − vt* at the colony front. Colors from light to dark indicate increasing values of the swept parameter. Vertical dotted lines mark the labeled value of *Bo* (top) and the colony front at *ξ* = 0 (bottom).

We do not report a corresponding dimensional sweep of *v* versus *n* at fixed *r*_*max*_, *γ, Y*, and *K*. Because the consistency index *K* has units Pa · s^*n*^, its numerical value is only defined relative to a reference shear rate; holding *K* fixed while varying *n* therefore requires specifying that reference rate, a choice not dictated by the theory and to which the resulting dimensional velocity is highly sensitive.

#### Interpolating prediction across gravity, slip, and nutrient limitation

To connect the limiting behaviors derived above into a single description valid away from strict asymptotic limits, we construct a reduced prediction for the front speed that combines the mechanical length with the nutrient correction. For a fully yielded power-law fluid, the depth-integrated flux takes the asymptotic forms

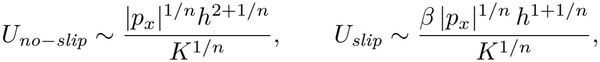

so that the ratio of slip to no-slip flux scales as *β/h*. This ratio diverges as *h →*0, so slip contributes disproportionately near the tip where the colony is thin. We therefore represent the combined mobility by the interpolating approximation Φ(*B, n*) = *n/*(2*n* + 1) + *C*_*s*_*B* in Eq. (19), which has the correct limits Φ *→ n/*(2*n* + 1) for *B ≪* 1 and Φ *∝ B* for *B* ≫ 1. The coefficient *C*_*s*_ can be larger than unity, reflecting the disproportionate contribution of slip near the tip.

Balancing flux divergence against local growth, *U/l* _*m*_ *∼ r*_*max*_*h*_*\**_, gives the pressure gradient scale

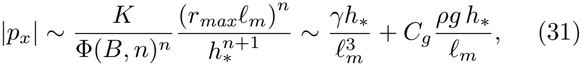

where *C*_*g*_ is an *O*(1) coefficient that captures how the front geometry changes as gravity becomes dominant over capillarity. Eq. (31) is an implicit equation for *l*_*m*_ which, by construction, reproduces the capillary, gravity-dominated, and slip-dominated asymptotic scalings derived above. In evaluating the prediction, we solve Eq. (31) as an equality.

We then write the speed as

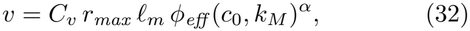

where *C*_*v*_ is an *O*(1) prefactor, *l*_*m*_ is obtained from Eq. (31), and *ϕ*_*eff*_ accounts for nutrient limitation through the front-edge concentration *c*_0_. The coefficients *C*_*v*_, *C*_*g*_, *C*_*s*_, and *C*_*h*_ are obtained from a single joint fit to the *Bo, B*, and Δ sweeps (Table 3).

**Table 3.** Best-fit coefficients for the interpolating speed predictions Eq. (32) and Eq. (40). Power-law values are obtained from a joint fit to the *Bo, B*, and Δ sweeps; yield-stress values from the *Bo* and *K*_*M*_ sweeps. *C*_*s*_ does not appear in the yield-stress prediction because the front width is set by the yield condition, which is independent of slip at leading order.

| Parameter | Power-law | Yield-stress |
|---|---|---|
| *C<sub>v</sub>* | 0.215 | 0.468 |
| *C<sub>g</sub>* | 1.254 | 0.544 |
| *C<sub>s</sub>* | 38.0 | − |
| *C<sub>h</sub>* | 0.345 | 0.709 |

This procedure produces a single reduced description of the front speed across the *Bo, B*, and Δ sweeps, using parameters fitted to those data. Without any additional adjustment, the same fitted parameters also predict the *K*_*M*_ dependence and the dimensional parameter sweeps in *r*_*max*_, *γ, K*, and *Y* (continuous red curves in Figs. 2 and 3). This agreement supports a picture in which mechanics and growth parameters select the spreading length and baseline speed, while nutrient limitation enters mainly through a reduction in the effective growth rate.

### Yield-stress colonies

We now turn to the experimentally relevant regime in which the colony has a finite yield stress *τ*_0_ *>* 0. As discussed above, experimental yeast colonies are characterized by *T*_0_ ≫ 1, so they are not described by the fully yielded power-law limit discussed above. Instead, flow is confined to a yielded layer near the substrate, while the bulk of the colony is transported as an unyielded plug. This qualitatively changes the mechanically selected front width and, in turn, the propagation speed.

#### A yield-stress–selected spreading length

For yield-stress fluids, the yielded thickness *ζ* (Eq. 4) enters as a multiplicative factor in Eq. (3) and is only positive if *h*∥*∇p*∥ *> τ*_0_. Thus, local flow occurs only where the local pressure gradient is large enough to overcome the yield stress. This introduces a new mechanical length scale, *l*_*yield*_, defined by the condition that the stress at the front is just sufficient to yield the colony. In the capillary limit (*Bo ≪* 1):

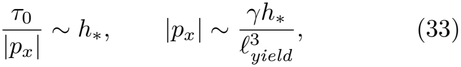

which gives

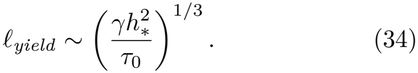

Thus, unlike the power-law case where the mechanical width is set by balancing growth against viscous transport, the large-*T*_0_ regime is controlled by the distance over which the front can sustain stresses above yield. In particular, *l*_*yield*_ can become smaller than both *l*_*cap*_ and *l*_*grav*_, and in the experimentally relevant regime *T*_0_ ≫1 it is this yield-stress–selected length that controls propagation.

#### Consequence for slip

A consequence of Eq. (34) is that the leading-order mechanical length for *T*_0_ ≫ 1 no longer depends on slip. The reason is that *l*_*yield*_ is determined by the stress condition *τ*_0_*/*| *p*_*x*_| *∼h*_*\**_, which depends on the pressure gradient but not on the mobility prefactor multiplying the flux. Therefore, unlike in the power-law case, where slip changes the leading-order mechanical width, the front velocity in the large-*T*_0_ regime is only weakly affected by *B* or *β* (Fig. 4).

**Fig. 4.**
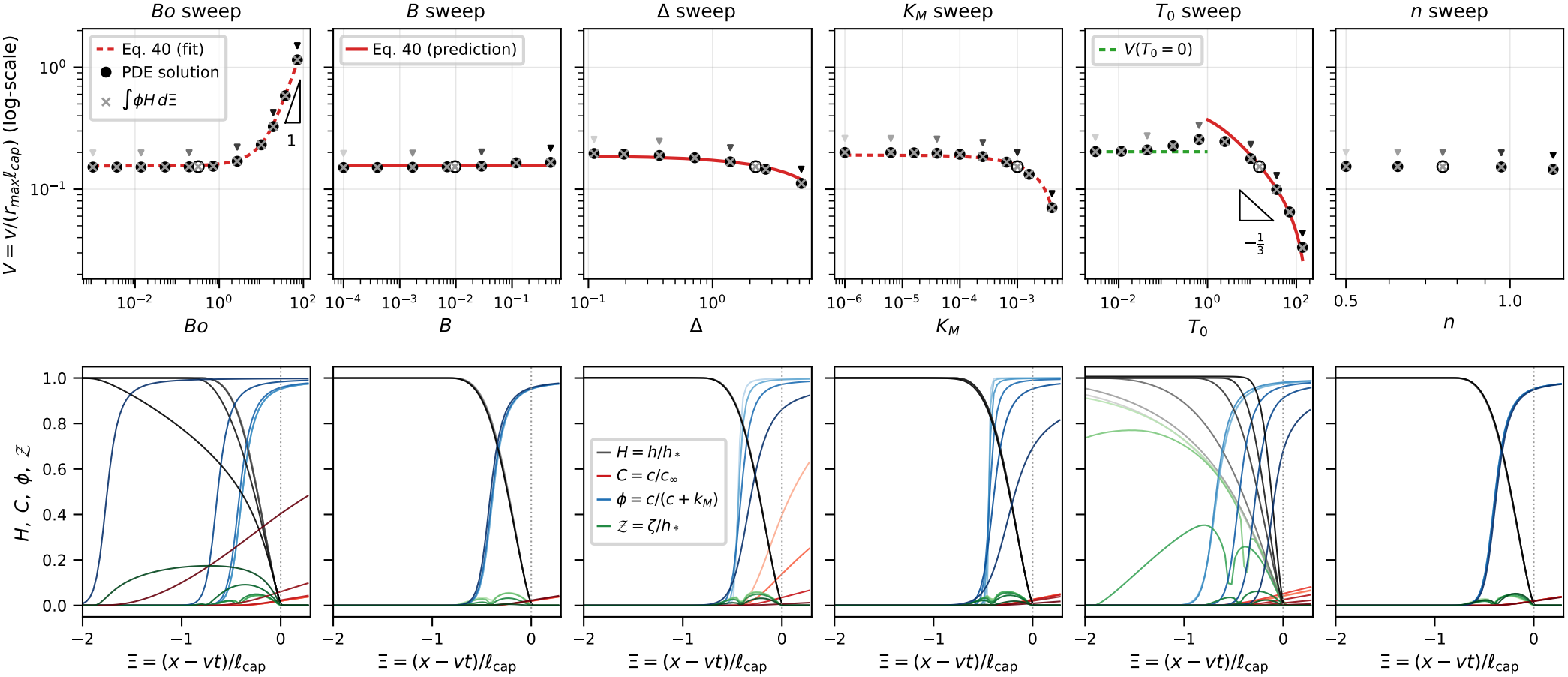
Velocity dependence on nondimensional groups for *τ*_0_ *>* 0 (yield-stress colonies). (*Top*) Nondimensional front speed *V* as a function of *Bo, B*, Δ, *K*_*M*_, *T*_0_, and *n*. Black circles: PDE solutions. Red curve: Eq. (40) (fit) (*Bo* and *K*_*M*_ panels) and Eq. (40) (prediction) (*B*, Δ, and *T*_0_ panels; for *T*_0_ *≥* 1 in the latter). No prediction is shown for the *n* sweep, because scaling analysis cannot predict velocity dependence on the nondimensional parameter *n* (see text). Gray crosses: *∫ ϕH d* Ξ, the exact traveling-wave speed identity Eq. (11). Small triangles mark data points for which profiles are plotted in the bottom row, with the corresponding *H* curve color. Open circles mark the reference parameter values. Triangles in the *Bo* and *T*_0_ panels indicate the predicted asymptotic mechanical scaling exponents at large *Bo* and large *T*_0_, 1 (*V ∝ Bo*) and 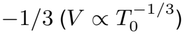, respectively, without nutrient correction. The dashed green line in the *T*_0_ panel marks the power-law (*T*_0_ = 0) limit. (*Bottom*) Corresponding traveling-wave profiles of the normalized colony height *H* = *h/h*_*\**_, glucose concentration *C* = *c/c*_*∞*_, Monod factor *ϕ* = *c/*(*c* + *k*_*M*_ ), and yielded-layer thickness Ƶ = *ζ/h*_*\**_ as functions of the co-moving coordinate Ξ = (*x − vt*)*/l*_*cap*_ at the colony front. Colors from light to dark indicate increasing values of the swept parameter. The vertical dotted line marks the colony front at Ξ = 0.

#### Mechanical scaling limits

The same reasoning used above for power-law colonies can be applied here, but with the yield-stress–selected width replacing the fully yielded spreading length. Before deriving the large-*T*_0_ asymptotics, we note that the *T*_0_ sweep of Fig. 4 reveals a non-monotonic dependence of *V* on *T*_0_: the speed first *increases* as *T*_0_ grows from zero, before eventually decreasing as *T*_0_≫ 1. This non-monotonicity arises because, at moderate *T*_0_, the yield stress primarily reshapes the colony profile rather than suppressing flow: the front becomes steeper, increasing ∫ *ϕH d*Ξ, the nondimensional form of the integral in Eq. (11) with *H* = *h/h*_*\**_ and Ξ = (*x − vt*)*/ l*_*cap*_, through a change in the height profile *H* while *ϕ* remains relatively unaffected. Only once *T*_0_ is large enough that the yield-stress–selected length *l*_*yield*_ becomes the dominant mechanical scale does the speed begin to decrease with increasing *T*_0_.

In the capillary-dominated large-*T*_0_ regime, *l*_*m*_ *∼ l*_*yield*_ (Eq. 34), so that *v ∼ r*_*max*_ℓ_*m*_ gives

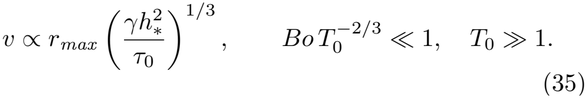

In nondimensional form, this reads 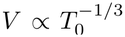. In the *T*_0_ sweep of Fig. 4, the decline of *V* is close to this − 1*/*3 slope around the reference value *T*_0_ ≈ 15; at larger *T*_0_ it becomes steeper, as nutrient limitation further reduces the speed, as discussed below. Compared with the power-law result, the exponents are qualitatively different: the speed scales linearly with *r*_*max*_ because ℓ_*yield*_ itself contains no dependence on *r*_*max*_.

When gravity dominates capillarity, the front pressure gradient scales instead as |*p*_*x*_| *∼ ρgh*_*\**_*/*ℓ_*m*_. Imposing the yield condition *τ*_0_*/*|*p*_*x*_| *∼ h*_*\**_ then gives

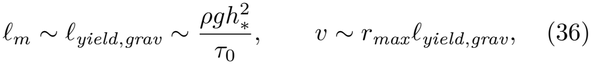

so that

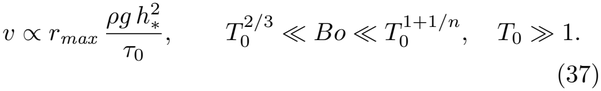

Here gravity is compared with capillarity at the selected width, 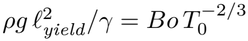, which is about 0.05 at the reference values. The upper limit on *Bo* ensures that the post-yield viscous stress remains small compared with the yield stress at the gravity-selected width. In nondimensional form, *V ∝ Bo* at fixed *T*_0_, a steeper dependence than the power-law result *V ∝ Bo*^1*/*(*n*+1)^, reflecting the fact that in the yield-stress regime the spreading length grows faster with gravity because it is set by a stress threshold rather than a viscous balance. This transition is visible in the *Bo* sweep of Fig. 4, where the data steepen toward slope 1 at large *Bo*. In both regimes the speed remains proportional to *r*_*max*_ because the yield-stress–selected width is independent of growth rate.

#### Dimensional scaling predictions

The scaling Eqs. (35)–(37) make explicit predictions for how the front speed depends on dimensional parameters. In the capillary-dominated regime 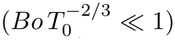, by Eq. (35) *v* scales linearly with *r*_*max*_, as *γ*^1*/*3^, and as *Y* ^2*/*3^ through *h*_*_ = *Yh*_*gel*_*c*_∞_. In the gravity-dominated regime 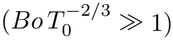, Eq. (37) gives a steeper *Y* ^2^ dependence on colony height. Notably, while in the power-law case *K* enters the front speed through the viscous balance setting ℓ_*m*_, here *K* characterizes post-yield viscous resistance and drops out at leading order: the front width is set instead by the yield condition 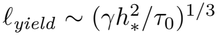, which involves only *γ* and *τ*_0_. For the same reason, *n* does not appear in the leading-order yield condition, and the nondimensional *n* sweep (Fig. 4) shows only a weak dependence of *V* on *n* over the range explored.

We test these predictions by sweeping *r*_*max*_, *Y, γ*, and *K* independently in numerical simulations (Fig. 5). The simulated front speed grows nearly linearly with *r*_*max*_. The *γ* sweep remains capillary-dominated 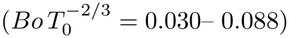, but the speed increases more steeply than the mechanical prediction *γ*^1*/*3^ of Eq. (35), approaching it only at the largest *γ*. The difference arises because nutrient limitation weakens as the front widens with increasing *γ*, and it is captured by the nutrient-corrected prediction Eq. (40) introduced below. For the *K* sweep, the data confirm a very weak dependence on *K* for *T*_0_ ≫1, with a dependence recovering as *T*_0_ decreases and the viscous term becomes comparable to the yield stress; the interpolation captures this trend but underestimates the decrease at the largest *K*, where *T*_0_ *≈* 3. For the *Y* sweep,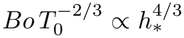 increases with *Y* from about 0.02 to 4, so the mechanics cross from capillary-dominated at small *Y* toward gravity-dominated at large *Y*, without reaching the gravity limit: the dependence on *Y* steepens at large *Y* but remains shallower than *Y*^2^. At low *Y*, where capillarity dominates, the front becomes nutrient-limited and the correction described below reduces the front speed, so the dependence on *Y* is steeper than *Y* ^2*/*3^ there as well.

**Fig. 5.**
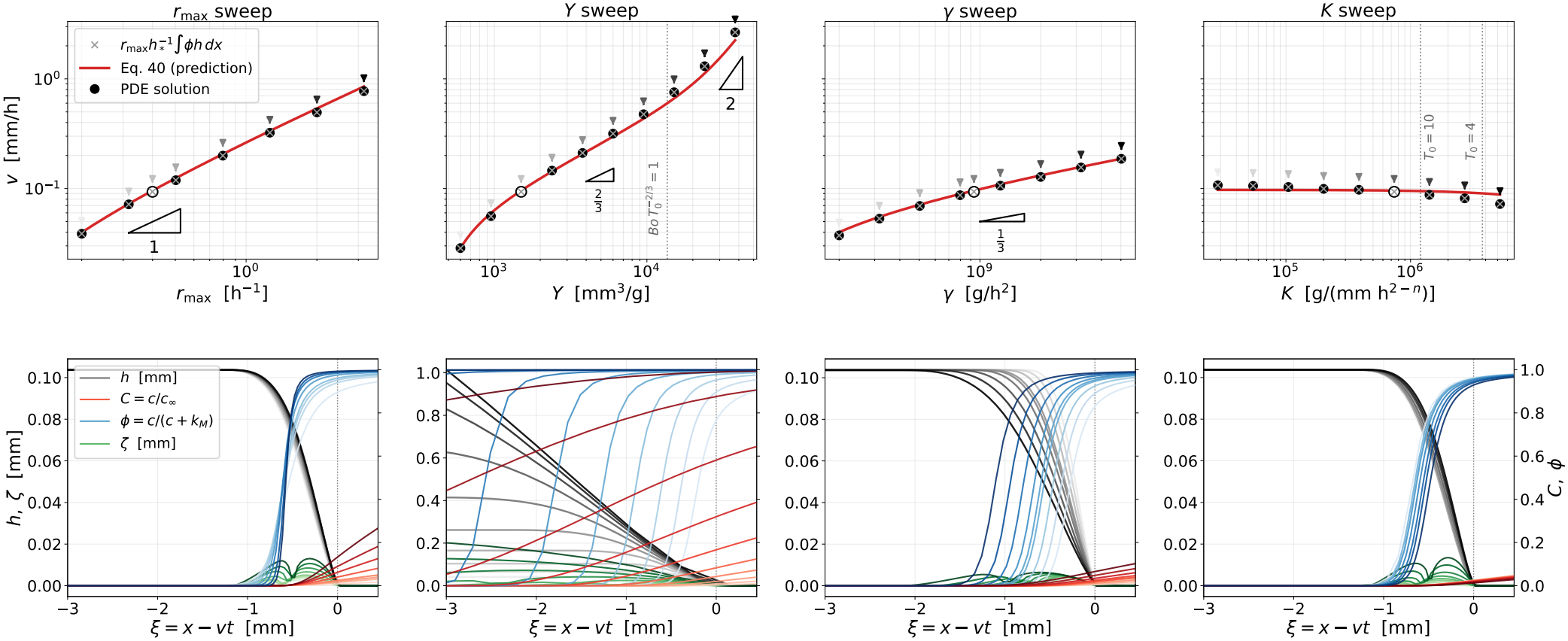
Velocity dependence on dimensional parameters for *τ*0 *>* 0 (yield-stress colonies). (*Top*) Dimensional front speed *v* as a function of *rmax, Y, γ*, and *K*. Black circles: PDE solutions; red curves: Eq. (40) (prediction) using parameters fitted to the nondimensional sweeps; gray crosses: 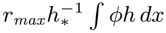, the exact traveling-wave speed identity Eq. (11). Open circles mark the reference parameter values. Small triangles mark data points for which profiles are plotted in the bottom row, with the corresponding *h* curve color. The triangle in the *rmax* panel indicates the predicted scaling exponent 1 (*v ∝ rmax* ), consistent with Eq. (35). In the *Y* panel, the triangle with slope 2*/*3 indicates the capillary-dominated prediction (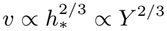, Eq. 35), and the triangle with slope 2 indicates the gravity-dominated prediction (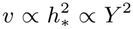, Eq. 37). The triangle in the *γ* panel indicates the predicted exponent 1*/*3 (*v ∝ γ*^1*/*3^, Eq. 35). (*Bottom*) Corresponding traveling-wave profiles of the colony height *h*, yielded-layer thickness *ζ*, normalized glucose concentration *C*, and Monod factor *ϕ* as functions of the co-moving (dimensional) coordinate *ξ* = *x − vt* at the colony front. Colors from light to dark indicate increasing values of the swept parameter. Vertical dotted lines mark the labeled values of nondimensional groups (top) and the colony front at *ξ* = 0 (bottom).

#### Nutrient-limited correction

The exact traveling-wave identity Eq. (11) still implies that the velocity is controlled by the overlap between the front profile and the local growth factor *ϕ* (*c*). As in the power-law case, numerical simulations show that changes in Δ and *K*_*M*_ modify the nutrient field much more strongly than the front shape, so nutrient effects enter primarily through *ϕ*_*eff*_ . We therefore apply the same gradient-weighted effective Monod factor introduced above. Because in the large-*T*_0_ regime ℓ_*m*_ no longer depends on *r*_*max*_, replacing *r*_*max*_ by *r*_*max*_*ϕ*_*eff*_ changes the speed only linearly, giving

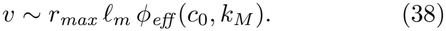

#### Interpolating prediction

Guided by these limits, we use the same reduced strategy as in the power-law case, but with a simpler interpolation appropriate to the yield-stress regime. Because the leading-order yield-stress–selected width is independent of slip, we do not include the mobility factor Φ in the mechanical balance; any constant it would contribute to the viscous term is subdominant for *T*_0_≫1. Instead, we estimate the mechanical length from the implicit stress balance

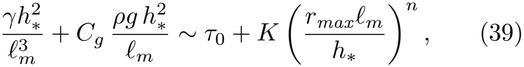

where *C*_*g*_ = *O*(1) accounts for profile changes across the capillary–gravity crossover. In the large-*T*_0_ limit, the viscous term becomes subdominant and Eq. (39) reduces to the yield-stress–selected balances derived above, while for smaller *T*_0_ it provides a smooth interpolation toward the mixed yield–viscous regime.

The front speed is then written in the same reduced form as in the power-law case, Eq. (32), with α = 1 in the yield-stress regime,

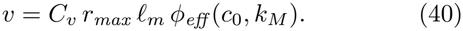

Here *C*_*v*_ is a yield-stress prefactor relating the mechanically selected length to the selected front speed, while *ϕ*_*eff*_ accounts for nutrient limitation through the front-edge glucose concentration *c*_0_. The parameters *C*_*h*_, *C*_*v*_, and *C*_*g*_ are calibrated jointly against the *Bo* and *K*_*M*_ sweeps (Table 3). The resulting parameter set is then used, without further adjustment, to predict the Δ, *B*, and *T*_0_ dependence as well as the dimensional trends (continuous red curves in Figs. 4–5).

## Discussion

Our analysis shows that steady-state microbial colony expansion on surfaces is governed by the interplay between biomass production, nutrient transport, and the rheology of the colony material. The front speed is selected by a mechanically determined invasion wave: growth creates biomass within a narrow active region near the colony edge, but the expansion velocity is set by how efficiently that biomass can be redistributed by pressure-driven flow. This coupling between mechanics and metabolism leads to scaling laws that depend on the constitutive behavior of the colony material.

The mechanical length scale controlling the front width can be set either by a viscous balance (*T*_0_ ≪1), in which case flow parameters such as *n* and *K* enter the speed prediction, or by a plasticity threshold (*T*_0_≫1), in which case only the parameters entering the yield condition matter. This is well exemplified by the large-*T*_0_ capillary-dominated, yield-stress regime: the front width ℓ_*yield*_ is determined by the condition *τ*_0_*/*|*p*_*x*_|*∼h*_*\**_, which involves only *γ* and *τ*_0_ through the capillary pressure gradient. The flow index *n* and consistency *K*, which govern viscous deformation above the yield point, therefore drop out of the leading-order speed prediction Eq. (35) entirely, unlike in the power-law case, where *γ* and *K* set the mechanical spreading length; in the yield-stress regime that role passes to *γ* and *τ*_0_. The transition between these two regimes, controlled by *T*_0_, thus represents a qualitative change in which physical processes set the expansion speed.

Changing the volumetric yield *Y* drives a comparable crossover, from capillary- to gravity-dominated spreading, primarily through its effect on the Bond number. This role of yield reflects how biomass accumulation drives lateral spreading in our colonies, in contrast to motility-driven microbial range expansion, which has been described using Fisher–Kolmogorov-type models [26–28] and extensions incorporating directed motility [29, 30]. In the homogeneous, unbiased Fisher–Kolmogorov limit, *Y* sets the carrying capacity behind the front but drops out of its speed, 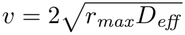 when nutrients ahead of the front are saturating, where *D*_*eff*_ is the effective diffusivity of the cells (SI). In nutrient-replete chemotactic expansion, motility and chemotactic sensitivity also contribute to speed, while yield does not enter the leading-order speed scaling. In biomass-driven spreading, *Y* instead sets the colony thickness *h*_*\**_ = *Y h*_*gel*_*c*_*∞*_, which enters the stress balance driving lateral spreading. A larger yield produces a thicker, heavier colony, and the resulting increase in the Bond number can shift spreading from capillary to gravity dominated. In the power-law regime, the thickness dependence crosses over from 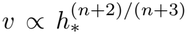 to 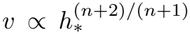 in the yield-stress regime, it crosses from 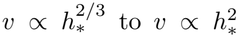. Yield is therefore both a metabolic and a mechanical control parameter.

The three-dimensional simulations of the companion paper test these scaling predictions in a more realistic setting, and five of the seven predicted exponents are recovered, without adjustment, to good approximation. The consistency index, flow index, and slip length drop out of the leading-order speed, as the yield condition requires, and the simulated exponents for all three are near zero; and because the yield-stress–selected width depends on *γ* and *τ*_0_ only through their ratio, the theory predicts equal-magnitude, opposite-sign exponents, with the simulations giving +0.29 and *−*0.26 against the *±*1*/*3 predicted here. The exceptions are the growth traits: over the experimental window the simulations give 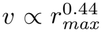 and *Y* ^0.39^, roughly half the exponents of 1 and 2*/*3 predicted here.

That difference is a property of the transient, not of the simplifications made here. Repeating the one-dimensional traveling-wave numerical integrations with the more realistic growth closure of the companion paper, in which growth saturates once colony thickness exceeds an active layer set by nutrient penetration, leaves the converged exponents on *r*_*max*_ and *Y* unchanged. Repeating the companion paper’s own simulations in the linear geometry analyzed above, but on domains large enough that the front is never limited by the far boundary and retaining the depth-resolved treatment of glucose diffusion in the agar, the measured *r*_*max*_ and *Y* sensitivities likewise rise steadily toward the values predicted here at long times. Neither the growth closure nor the depth-resolved treatment of nutrient in the agar, retained in both of these tests, therefore alters the asymptotic exponents; what separates the two descriptions is instead how long the front takes to reach that limit. For colonies of the size and composition studied in the companion paper, the asymptotic regime lies far beyond the duration of an experiment. A sublinear dependence on growth rate is what experiments show: varying the maximal specific growth rate of *E. coli* colonies with sulfanilamide, Pirt [31] reported radial expansion rates increasing approximately as the square root of the growth rate; a power-law fit to his data gives an exponent of 0.39*±* 0.09 (SE; see the SI of the companion manuscript), consistent with the sublinear scaling recovered on the timescale of laboratory experiments.

Our results have direct evolutionary implications. Surface colonization allows microbial communities to access new nutrient sources, occupy territory ahead of competitors, and escape locally deteriorating conditions [32], all processes for which faster expansion confers a selective advantage. The scaling laws derived here define a quantitative fitness landscape over the space of rheological and metabolic traits whose shape emerges directly from the mechanics and nutrient transport governing colony spreading, making explicit which parameters evolution can act on and how changes in one can compensate for changes in another, as illustrated by the neutral tradeoff contours in Fig. 6. Such tradeoffs are a recurring feature of evolutionary adaptation [33, 34]: beneficial mutations rarely optimize a single trait in isolation, and the net fitness effect of a mutation depends on how its costs and benefits combine across multiple traits.

**Fig. 6.**
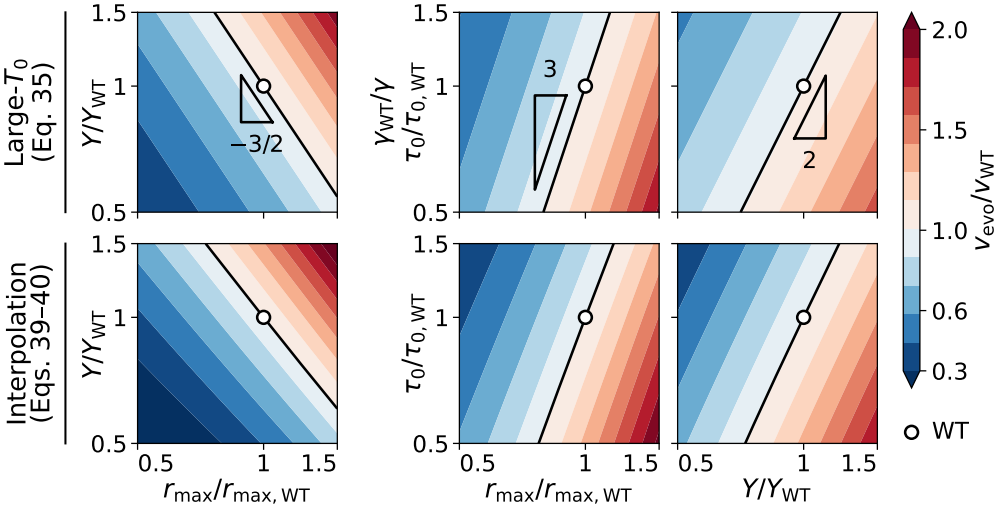
Local tradeoffs in yield-stress colony expansion speed. Colors show *v*_evo_*/v*_WT_ as the two indicated parameters vary, with all others fixed at wild-type (WT) values. Black contours mark equal speed to WT, and open circles mark WT. The upper row (“Large-*T*_0_”) uses the capillary-dominated scaling 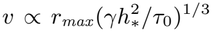 from Eq. (35), with *h*_*\**_ = *Y h*_*gel*_*c*_*∞*_. The lower row (“Interpolation”) uses *v* = *C*_*v*_*r*_*max*_*l*_*m*_*ϕ*_*eff*_ (*c*_0_, *k*_*M*_ ) from Eq. (40), with front width *l*_*m*_ from the stress balance in Eq. (39) and nutrient limitation captured by *ϕ*_*eff*_ . Upper-row triangles show the neutral tradeoffs 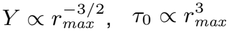, and *τ*_0_ *∝ Y* ^2^. The vertical axis shared by the last two upper panels can also be read as the fold change *γ*_WT_*/γ* at fixed *τ*_0_.

The evolution experiment of the companion paper bears this out. A clone isolated from a population selected for faster expansion on nutrient agar had a reduced yield stress (*τ*_0_*/τ*_0,anc_ = 0.5*±* 0.1) while its growth rate (*r*_*max*_*/r*_*max*,anc_ = 0.9 *±*0.1) and volumetric yield (*Y/Y*_anc_ = 0.8 *±*0.1) both declined, yet it expanded 13% *±*4% (mean*±* SD) faster than its ancestor. This is the tradeoff structure of Eq. (35) navigated by evolution: adaptation proceeded through the mechanical parameter, against concurrent deterioration in both growth traits, even though the framework predicts expansion speed to be at least as sensitive to the latter. Quantitatively, the traveling-wave simulations predict a 1.4% increase in expansion speed: the rheological changes outweigh the two physiological costs in the steady front, but the predicted gain falls short of the observed 13%*±* 4% increase. The full three-dimensional simulations, parameterized with the same measured traits, give a gain in speed of about 8– 12%, depending on time, in agreement with experiments. The steady-state landscape therefore identifies how the traits trade off against one another: a lower yield stress accelerates spreading, while reductions in growth rate or volumetric yield slow it, so that a mutation altering all three is favorable only if the mechanical gain outweighs the physiological costs. The magnitude of the advantage, by contrast, is captured only by the full three-dimensional simulations, which include the transient dynamics absent from the steady-state theory.

Because expansion speed depends on rheology, selection can act on the mechanics of expansion directly: rheological traits are tunable by mutations affecting adhesion, extracellular matrix composition, and cell shape. Such mutations need not leave growth traits unaffected, however, and adaptation may proceed along tradeoffs between mechanics and physiology of the kind seen here rather than optimizing either in isolation. Either way, material properties are a target of selection determining fitness during surface colonization, and one that may have been so far underappreciated. More broadly, microbial colonies behave as rheologically complex fluids, so their constitutive law becomes part of the speed-selection problem: understanding range expansion in such settings requires integrating growth, transport, and rheology into a unified framework of the kind developed here.

## Materials and Methods

### Governing equations

The derivation of the governing equations from mass and momentum conservation is provided in the SI, along with their nondimensionalization.

### Numerical simulations

All simulations were performed in nondimensional form. We rescaled colony height by *h*_*\**_, glucose concentration by *c*_*∞*_, horizontal lengths by *ℓ*_*cap*_, and time by 1*/r*_*max*_, defining *H* = *h/h*_*\**_, *C* = *c/c*_*∞*_, *X* = *x/ℓ*_*cap*_, and *T* = *r*_*max*_*t*. We solved the resulting nondimensional form of Eqs. (6)–(7) (SI) in one spatial dimension on a uniform grid with spacing *δX*, using an explicit Euler time integration and second-order centered differences for all spatial derivatives. Fluxes were evaluated on staggered faces, with the yielded thickness computed locally at each face; the resulting divergence update is conservative by construction. Symmetry was imposed at the origin via ghost layers filled by reflection. At the far boundary, a zero-gradient (Neumann) condition was imposed on *H* and *C*. This imposes zero glucose flux; the colony flux vanishes there because the domain was chosen large enough that the front never reached the boundary, so that *H* = 0 there. Simulations were implemented in CUDA and run on GPU hardware. Spatial convergence was verified by repeating key parameter sweeps at successively finer spatial step size *δX*. All simulations reported here were performed with spatial and temporal step sizes *δX* = 1*/*30 and *δT* = 10^*−*6^. The simulation domain length was varied with parameter values to ensure sufficient space for the establishment of a steadily propagating front. Simulations were terminated when the front reached half the domain length, preventing nutrient depletion at the far boundary. Convergence of the front to steady propagation was verified for all simulations both visually and by comparing the numerically measured propagation speed against the traveling-wave identity Eq. (11), evaluated using the simulated profiles *h*(*ξ*) and *ϕ*(*ξ*) at the final time point.

### Interpolating predictions

All power-law interpolating predictions (Figs. 2 and 3) use *α* = 3*/*(*n* + 3), its *Bo* ≪ 1 value, rather than the crossover reported in Eq. (26). In the dimensional sweeps *ϕ*_*eff*_ stays between 0.83 and 0.98, so this choice changes the predictions by at most a few percent.

### Rheology measurements

Herschel–Bulkley parameters (*τ*_0_, *K, n*) were obtained from steady-state flow curves measured with a parallel-plate rheometer. Briefly, colonies were inoculated on Yeast-Peptone-Dextrose (YPD) agar plates and grown for 10 days. Then, colonies were scraped from the agar using a razor blade and loaded on the parallel-plate rheometer. The shear stress was recorded over a logarithmic ramp of imposed shear rates, and the three Herschel–Bulkley parameters were extracted by nonlinear least-squares fitting of Eq. (1) to the resulting flow curve. Parameter values reported here differ slightly from those in the companion paper because they were obtained from an independent biological replicate of strain yAG43. Rheology measurements for the ancestor and evolved strains are described in the companion manuscript.

### Growth rate measurements

Maximal growth rates of the ancestor (yAG48) and evolved (yKR16) strains were measured by time-lapse microscopy of microcolonies growing on 1% YPD-agar pads at 30 °C, as described in the companion manuscript. Briefly, cells in each microcolony were counted over time, and the growth rate of each strain was estimated from the increase of the logarithm of the cell count pooled across microcolonies; the reported uncertainties are bootstrap standard errors obtained by resampling microcolonies.

### Use of AI tools

ChatGPT (OpenAI) and Claude (Anthropic) were used to refine the wording of the manuscript and to improve the simulation and analysis code. All AI-assisted text and code were reviewed and verified by the authors, who take full responsibility for the content of this work.

## Acknowledgments

We thank Andrea Bertozzi, Andrew Murray, Eric Dufresne, Jonathan Bauermann, Marco Fumasoni, Nan Xue, Pete Diamessis, and members of the Giometto group for insightful discussions. We thank Marco Giometto for access to computational resources. GM acknowledges support by a Boehringer Ingelheim Fonds (BIF) PhD fellowship. KR acknowledges support by a Cornell Sloan Fellowship and by the National Institute of General Medical Sciences of the NIH, United States of America under award no. F31GM151814. SH acknowledges support from the National Science Foundation under Grant No. CBET-1554044. AG acknowledges support by the National Institute of General Medical Sciences of the NIH, United States of America under award no. R35GM147493 and by the Human Frontier Science Program award no. RGEC28/2023.

## Footnotes

1 Non-integer powers of the shear rate are understood relative to a fixed reference shear rate; the corresponding dimensional factor is absorbed into the consistency index *K*.

2 Here, *γ* is the air/colony surface tension, *ρ* is the colony density, and *g* is the gravitational acceleration. The pressure is written for a colony resting on top of the agar, the orientation considered throughout this paper; for the inverted plates used in the experiments of the companion manuscript, the hydrostatic term changes sign.

3 Note that the velocity dependence on *h*_*gel*_ is only relevant for thin agar plates, as our traveling-front analysis relies on the assumption that glucose is uniformly distributed within the agar column.

