## Supporting Information for "A yield condition selects the expansion speed of microbial colonies"

### Supporting Information for
### A yield condition selects the expansion speed of microbial colonies


Gabriele Manganelli, Katie Randolph, Sotoodeh Rassouli, Sarah Hormozi, Andrea Giometto


#### Glucose dynamics

Throughout, $\mathbf{x} = (x, y)$ denotes position along the substrate, $z$ the vertical coordinate, with $z = 0$ at the colony–agar interface, and $\nabla$ the gradient with respect to $\mathbf{x}$. Glucose diffuses within the agar, $-h_{gel} \leq z \leq 0$:

$$\frac{\partial c}{\partial t} = D \left( \nabla^2 c + \frac{\partial^2 c}{\partial z^2} \right), \tag{S1}$$

with a flux prescribed by

$$- D \left. \frac{\partial c}{\partial z} \right|_{z=0} = \frac{r_{max}}{Y} \, \phi(c_s) \, f(h, c_s) \tag{S2}$$

at the colony-agar interface ($z = 0$) and no flux at the agar bottom ($z = -h_{gel}$) and at the outer edge of the landscape. Here, $c_s = \left. c \right|_{z=0}$ is the glucose concentration at the agar surface.

##### Depth-averaged formulation

Our traveling-wave analysis represents glucose in the agar by a depth-averaged concentration. Here, we derive the exact depth-averaged balance and examine the approximations needed to close it, using the simple uptake closure $f(h, c_s) = h$. We define

$$\bar{c}(\mathbf{x}, t) = \frac{1}{h_{gel}} \int_{-h_{gel}}^{0} c(\mathbf{x}, z, t) \, dz.$$

Integrating Eq. (S1) over the gel depth and applying the top and bottom boundary conditions gives

$$\frac{\partial \bar{c}}{\partial t} = D \nabla^2 \bar{c} - \frac{r_{max}}{Y h_{gel}} \phi(c_s) \, h, \tag{S3}$$

where $c_s = c|_{z=0}$. This balance is exact, but it is not closed because the surface concentration $c_s$ need not equal $\bar{c}$.

**Fluctuation about the depth average.** We write

$$c(\mathbf{x}, z, t) = \bar{c}(\mathbf{x}, t) + \delta c(\mathbf{x}, z, t), \tag{S4}$$

with

$$\frac{1}{h_{gel}} \int_{-h_{gel}}^{0} \delta c(\mathbf{x}, z, t) \, dz = 0. \tag{S5}$$

Subtracting Eq. (S3) from the three-dimensional diffusion equation yields

$$\frac{\partial \delta c}{\partial t} = D \left( \nabla^2 \delta c + \frac{\partial^2 \delta c}{\partial z^2} \right) + \frac{r_{max}}{Y h_{gel}} \phi(c_s) \, h. \tag{S6}$$

Because $\bar{c}$ is independent of $z$, the boundary conditions are

$$- D \left. \frac{\partial \delta c}{\partial z} \right|_{z=0} = \frac{r_{max}}{Y} \phi(c_s) \, h, \qquad \left. \frac{\partial \delta c}{\partial z} \right|_{z=-h_{gel}} = 0. \tag{S7}$$

Eqs. (S6)–(S7), together with the zero-mean condition, specify the fluctuation without a well-mixed approximation.

**Local quasi-steady vertical correction.** To estimate the difference between surface and average concentrations, we neglect the time derivative and horizontal diffusion of the fluctuation:

$$\frac{\partial \delta c}{\partial t} \approx 0, \qquad \nabla^2 \delta c \approx 0. \tag{S8}$$

The ratio of the vertical diffusion time $t_z = h_{gel}^2/D$ to the growth time $t_g = 1/r_{max}$ is

$$\epsilon_g = \frac{t_z}{t_g} = \frac{r_{max} h_{gel}^2}{D}. \tag{S9}$$

For the reference parameters in Table 1, $t_z \simeq 5.7$ h, $t_g = 2.5$ h, and $\epsilon_g \simeq 2.3$. For comparison, mean-zero perturbations in a slab with a prescribed surface flux have a slowest vertical relaxation time $t_z/\pi^2 \simeq 0.6$ h. This is shorter than the growth time, but the surface flux here depends on $c_s$, and the ratio $\epsilon_g/\pi^2 \simeq 0.23$ does not provide a strong separation of timescales. Neglecting horizontal diffusion additionally requires the lateral scale of variation to exceed the gel depth. The representative glucose length is about 2.3 mm, compared with $h_{gel} \simeq 3.45$ mm, so this condition is not assured throughout the front. We therefore use Eq. (S8) as a local approximation rather than a controlled limit.

Under this approximation, Eq. (S6) becomes

$$D \frac{\partial^2 \delta c}{\partial z^2} = -\frac{r_{max}}{Y h_{gel}} \phi(c_s)\, h. \tag{S10}$$

Integrating twice, applying the no-flux condition at $z = -h_{gel}$, and imposing the zero-mean condition gives

$$\delta c(\mathbf{x}, z, t) = \frac{r_{max} h}{2DY h_{gel}} \phi(c_s) \left( \frac{h_{gel}^2}{3} - (z + h_{gel})^2 \right). \tag{S11}$$

At the gel surface, using $h_* = Y h_{gel} c_\infty$, this gives the implicit relation

$$c_s = \bar{c} - \frac{\epsilon_g}{3} \frac{h}{h_*}\, c_\infty \phi(c_s). \tag{S12}$$

The depth-averaged approximation is expected to improve for shallower gels: reducing $h_{gel}$ shortens the vertical diffusion time and reduces the surface-to-average concentration difference in Eq. (S12). It also makes the gel depth smaller relative to the lateral nutrient-variation scale, provided that scale does not decrease comparably.

Eq. (S12) indicates that surface depletion can be appreciable even when vertical relaxation is relatively fast. In particular, $k_M \ll c_\infty$ alone does not guarantee that $\phi(c_s) \approx \phi(\bar{c})$. To see this, let $C = \bar{c}/c_\infty$, $C_{\text{surf}} = c_s/c_\infty$, $K_M = k_M/c_\infty$, $H = h/h_*$, and $\Gamma = (\epsilon_g/3)\, H$. For the Monod factor, Eq. (S12) reads

$$C = C_{\text{surf}} + \Gamma\, \frac{C_{\text{surf}}}{C_{\text{surf}} + K_M}. \tag{S13}$$

If $0 < C < \Gamma$, then as $K_M \to 0$, $C_{\text{surf}} \to 0$ and $\phi(c_s) \to C/\Gamma$, whereas $\phi(\bar{c}) \to 1$. The local quasi-steady correction therefore identifies conditions under which the well-mixed uptake approximation can fail; whether they occupy a substantial part of a traveling front depends on its coupled height and nutrient profiles.

For analytical tractability, our traveling-wave simulations and scaling analysis adopt the additional closure $\phi(c_s) \approx \phi(\bar{c})$. With this modeling approximation, Eq. (S3) becomes

$$\frac{\partial \bar{c}}{\partial t} = D \nabla^2 \bar{c} - \frac{r_{max}}{Y h_{gel}} \phi(\bar{c})\, h. \tag{S14}$$

In the following and in the main text, we drop the bar on $\bar{c}$.

#### Glucose profile beyond the colony

Beyond the colony we have $h = 0$, thus in the traveling-wave frame $\xi = x - vt$, the dimensional glucose field $c(\xi)$ satisfies

$$-vc'(\xi) = Dc''(\xi). \tag{S15}$$

The bounded solution matching $c \to c_\infty$ as $\xi \to +\infty$ reads

$$c(\xi) = c_\infty \left(1 - A\, e^{-\xi/\lambda_c}\right), \tag{S16}$$

with an exponential recovery length

$$\boxed{\lambda_c = \frac{D}{v}.} \tag{S17}$$

For the reference parameters (Table 1), the simulated front speed is $v \simeq 0.093$ mm/h ($V \simeq 0.15$; open circles in Figs. 4 and 5), which gives $\lambda_c \simeq 22$ mm. Eq. (S17) shows that faster-expanding colonies create steeper glucose gradients. The diffusive flux just outside the front is therefore

$$Dc'|_{\xi=0^+} = v(c_\infty - c_0). \tag{S18}$$

#### Glucose concentration at the colony leading edge

Next, we estimate the glucose concentration $c_0 = c(\xi = 0)$ at the leading edge of the traveling wave.

**Interior flux and glucose penetration depth.** Inside the colony, glucose is consumed over a characteristic penetration depth $\ell_{glu,in}$. Because $c$ increases with $\xi$, glucose diffuses toward the colony interior ($\xi < 0$), and the magnitude of the inward diffusive flux at the front is therefore

$$Dc'|_{\xi=0^-} \sim \frac{Dc_0}{\ell_{glu,in}}. \tag{S19}$$

In deriving Eq. (S19) we neglected the advective term $vc'$ relative to the diffusion term $Dc''$. This is justified by the smallness of the Péclet number based on the penetration depth, $\mathrm{Pe} = v\ell_{glu,in}/D \approx 0.02 \ll 1$ for the same reference simulation ($\ell_{glu,in} \simeq 0.4$ mm), indicating that glucose transport within the penetration zone is diffusion-dominated.

To estimate $\ell_{glu,in}$, we balance lateral diffusion against uptake. The uptake term is proportional to the depth-integrated consumption rate, which we estimate using $h_*$ as a characteristic height scale:

$$\frac{D\,c_0}{\ell_{glu,in}^2} \sim \frac{r_{max}}{Y h_{gel}} \frac{c_0}{c_0 + k_M} C_h h_* = C_h\, r_{max}\, c_\infty \frac{c_0}{c_0 + k_M}, \tag{S20}$$

where $C_h = O(1)$ is a geometric prefactor that accounts for the non-uniform colony height profile $h(x, t)$ near the front. Since $h_*$ is a bulk scale, using it uniformly overestimates the actual depth-integrated uptake near the tapered leading edge; $C_h < 1$ corrects for this. Eq. (S20) gives

$$\ell_{glu,in} \sim \sqrt{\frac{D(c_0 + k_M)}{C_h\, r_{max}\, c_\infty}}. \tag{S21}$$

**Self-consistent equation for $c_0$.** Imposing continuity of flux at $\xi = 0$, $Dc'|_{0^-} = Dc'|_{0^+}$, and substituting Eqs. (S18) and (S19):

$$\frac{Dc_0}{\ell_{glu,in}} \simeq v(c_\infty - c_0). \tag{S22}$$

Substituting Eq. (S21) and squaring both sides yields

$$\frac{c_0^2}{c_0 + k_M} = \frac{v^2}{c_\infty C_h\, D\, r_{max}} (c_\infty - c_0)^2. \tag{S23}$$

In nondimensional form, writing $C_0 = c_0/c_\infty$, $K_M = k_M/c_\infty$, and $\Delta = D/(r_{max}\ell_{cap}^2)$, Eq. (S23) becomes

$$\frac{C_0^2}{C_0 + K_M} = \frac{1}{C_h}\,\frac{V^2}{\Delta}\,(1 - C_0)^2, \tag{S24}$$

a cubic in $C_0$ that we solve numerically. In the limit $k_M \ll c_0$, Eq. (S24) reduces to $C_0 = \mathcal{A}(1 - C_0)^2$ with $\mathcal{A} = V^2/(C_h\,\Delta)$, independent of $k_M$, whose physical root is $C_0 = \big(1 + 2\mathcal{A} - \sqrt{1 + 4\mathcal{A}}\big)/(2\mathcal{A})$; for $\mathcal{A} \ll 1$, this gives $C_0 \approx \mathcal{A}$. Comparison with simulations of both power-law and yield-stress rheologies yields $C_h \approx 0.35$ (power-law) and $C_h \approx 0.71$ (yield-stress), confirming the $O(1)$ nature of the geometric correction.

#### Mass conservation

**Conservation of mass.** Multiplying Eq. (7) by $Y h_{gel}$ and adding Eq. (6), the growth and uptake terms cancel, leaving a local conservation law for colony height plus yield-scaled glucose, regardless of rheology:

$$\frac{\partial}{\partial t}\big(h + Y h_{gel} c\big) = -\frac{\partial}{\partial x}\left(U - Y h_{gel} D\,\frac{\partial c}{\partial x}\right). \tag{S25}$$

For a traveling wave, with $\xi = x - vt$, this reads $-v\,(h + Y h_{gel} c)' = -(U - Y h_{gel} D\,c')'$. Integrating over a finite interval $[\xi_1, \xi_2]$ of the moving frame gives

$$v\,\Big[h + Y h_{gel} c\Big]_{\xi_1}^{\xi_2} = \Big[U - Y h_{gel} D\,c'\Big]_{\xi_1}^{\xi_2}. \tag{S26}$$

We now take $\xi_1 \to -\infty$ and $\xi_2 \to +\infty$. Far behind the front, $h \to h_{-\infty}$ and $c \to 0$; far ahead of it, $h \to 0$ and $c \to c_\infty$; in both limits the profiles are flat, so $U \to 0$ and $c' \to 0$ and the right-hand side vanishes. Since $v \neq 0$,

$$\boxed{h_{-\infty} = Y h_{gel}\,c_\infty \equiv h_*.} \tag{S27}$$

#### Derivation of the governing equations

##### Derivation

###### *Height evolution equation from mass conservation*

Sources of mass for our living material, a mixture of interstitial fluid and cells, are located at the colony–agar interface, where water and nutrients from the nutrient agar gel are transferred to the colony at a rate that depends on the local (vertically-integrated) cell growth. As in Glucose dynamics, we take $z = 0$ at the colony–agar interface, so that the colony occupies $0 \le z \le h(\mathbf{x}, t)$ and the agar $-h_{gel} \le z \le 0$. The continuity equation reads:

$$\nabla \cdot \mathbf{u} = r_{max}\,\phi(c_s)\,f(h, c_s)\,\delta(z), \tag{S28}$$

where $\mathbf{u} = (u, v, w)$ is the fluid velocity, $\phi$ is described in the main text, $\delta$ is the Dirac delta, and, unlike in the rest of this SI, $\nabla$ denotes the three-dimensional gradient; this convention also applies to the momentum balance below. Integrating Eq. (S28) from $z = 0^-$, just below the interface, to the free surface $z = h$, so that the source is fully included, gives:

$$\int_{0^-}^{h} (\nabla \cdot \mathbf{u})\,dz = \int_0^h (\nabla_\parallel \cdot \mathbf{u}_\parallel)\,dz + [w]_{z=0^-}^{z=h} = \nabla_\parallel \cdot \mathbf{U}_\parallel - \mathbf{u}_\parallel\big|_{z=h} \cdot \nabla_\parallel h + w|_{z=h} = r_{max}\,\phi(c_s) f(h, c_s), \tag{S29}$$

where $\mathbf{U}_\parallel = \int_0^h \mathbf{u}_\parallel\,dz$, the symbol $\parallel$ represents coordinates parallel to the agar surface, and we used the boundary condition $w|_{z=0^-} = 0$, since the agar does not move. At the free surface, the kinematic boundary condition specifies that the surface moves with the local fluid velocity:

$$\frac{D}{Dt}\,(z - h(\mathbf{x}, t)) = w|_{z=h} - \frac{\partial h}{\partial t} - \mathbf{u}_\parallel\big|_{z=h} \cdot \nabla_\parallel h = 0, \tag{S30}$$

where $D/Dt$ is the material time derivative. Inserting Eq. (S30) in Eq. (S29) gives:

$$\frac{\partial h}{\partial t} = -\nabla_\parallel \cdot \mathbf{U}_\parallel + r_{max}\,\phi(c_s) f(h, c_s), \tag{S31}$$

which corresponds to Eq. (2) of the main text, where we dropped the symbol $\parallel$ to simplify notation and, in the depth-averaged formulation used there, replaced the surface concentration $c_s$ by the depth-averaged concentration $c$ (see Glucose dynamics).

##### *Dimensional momentum balance*

Let $\mathbf{u}(x, y, z, t)$ be the velocity, $p$ the pressure, and $\boldsymbol{\tau}$ the deviatoric stress (in this subsection only, $v$ denotes the $y$ component of velocity, not the front speed). The dimensional Cauchy momentum equation with gravity $\rho\mathbf{g} = (0, 0, -\rho g)$ is

$$\rho\,(\partial_t \mathbf{u} + \mathbf{u}\cdot\nabla\mathbf{u}) = -\nabla p + \nabla\cdot\boldsymbol{\tau} + \rho\mathbf{g}, \tag{S32}$$

where $\nabla$ is the three-dimensional gradient, i.e., componentwise

$$\rho(\partial_t u + \mathbf{u}\cdot\nabla u) = -\partial_x p + \partial_x \tau_{xx} + \partial_y \tau_{xy} + \partial_z \tau_{xz}, \tag{S33}$$

$$\rho(\partial_t v + \mathbf{u}\cdot\nabla v) = -\partial_y p + \partial_x \tau_{yx} + \partial_y \tau_{yy} + \partial_z \tau_{yz}, \tag{S34}$$

$$\rho(\partial_t w + \mathbf{u}\cdot\nabla w) = -\partial_z p + \partial_x \tau_{zx} + \partial_y \tau_{zy} + \partial_z \tau_{zz} - \rho g. \tag{S35}$$

We consider a colony of typical height $\mathcal{H}$ and lateral extent $\mathcal{L}$, and introduce the small aspect ratio

$$\varepsilon \equiv \frac{\mathcal{H}}{\mathcal{L}} \ll 1.$$

We nondimensionalize coordinates, velocities, and time as

$$x = \mathcal{L}\,\tilde{x}, \qquad y = \mathcal{L}\,\tilde{y}, \qquad z = \mathcal{H}\,\tilde{z}, \qquad u = \mathcal{U}\,\tilde{u}, \qquad v = \mathcal{U}\,\tilde{v}, \qquad w = \varepsilon\mathcal{U}\,\tilde{w}, \qquad t = \frac{\mathcal{L}}{\mathcal{U}}\,\tilde{t},$$

so that $\partial_x, \partial_y \sim \mathcal{L}^{-1}$ and $\partial_z \sim (\varepsilon\mathcal{L})^{-1}$. Pressure is scaled as $p = \mathcal{P}\,\tilde{p}$ and the shear components of the deviatoric stress as $\tau_{xz}, \tau_{yz} = \mathcal{T}\,\tilde{\tau}_{xz}, \mathcal{T}\,\tilde{\tau}_{yz}$ (the in-plane components are scaled below), where $\mathcal{P}$ represents the typical capillary or hydrostatic pressure, and $\mathcal{T}$ is a typical deviatoric stress.

In a yielded Herschel–Bulkley region, $\boldsymbol{\tau} = \left(2K\|\mathbf{D}\|^{n-1} + 2\tau_0/\|\mathbf{D}\|\right)\mathbf{D}$ and $\|\mathbf{D}\| = \sqrt{2\,\mathbf{D}:\mathbf{D}}$, where $\mathbf{D} = (\nabla\mathbf{u} + \nabla\mathbf{u}^{\mathsf{T}})/2$ is the rate-of-deformation tensor. In the case of simple shear, where the only nonzero velocity gradient is $\partial_z u = \dot{\gamma}_s$, one has $D_{xz} = D_{zx} = \dot{\gamma}_s/2$ and $\|\mathbf{D}\| = |\dot{\gamma}_s|$, so that the tensorial law above gives $\tau_{xz} = \tau_0\,\mathrm{sgn}(\dot{\gamma}_s) + K|\dot{\gamma}_s|^{n-1}\dot{\gamma}_s$, which reduces to the scalar Herschel–Bulkley relation in Eq. (1) for positive shear rate. Under thin–film kinematics $\mathcal{H}/\mathcal{L} = \varepsilon \ll 1$,

$$D_{xz}, D_{yz} \sim \frac{\mathcal{U}}{\mathcal{H}} = \frac{\mathcal{U}}{\varepsilon\mathcal{L}}, \qquad D_{xx}, D_{xy}, D_{yy} \sim \frac{\mathcal{U}}{\mathcal{L}} = \varepsilon\,\frac{\mathcal{U}}{\mathcal{H}},$$

so $\tau_{xx}, \tau_{xy}, \tau_{yy} = O(\varepsilon\,\tau_{xz})$. Choosing the vertical shear as stress scale ($\tau_{xz} \sim \mathcal{T}$), we have

$$\partial_x \tau_{xx} \sim \frac{1}{\mathcal{L}}\,(\varepsilon\mathcal{T}) = \frac{\varepsilon\mathcal{T}}{\mathcal{L}}, \qquad \partial_z \tau_{xz} \sim \frac{1}{\mathcal{H}}\,\mathcal{T} = \frac{\mathcal{T}}{\varepsilon\mathcal{L}},$$

and therefore

$$\frac{\partial_x \tau_{xx}}{\partial_z \tau_{xz}} \sim \frac{(\varepsilon\mathcal{T})/\mathcal{L}}{\mathcal{T}/(\varepsilon\mathcal{L})} = \varepsilon^2 \quad (\text{same for } \partial_y \tau_{xy}).$$

Nondimensionalizing as above, with the shear components $\tau_{xz}, \tau_{yz}$ scaled by $\mathcal{T}$ and the in-plane components $\tau_{xx}, \tau_{xy}, \tau_{yy}$ by $\varepsilon\mathcal{T}$, and dividing the $x$-momentum equation by $\mathcal{P}/\mathcal{L}$, we obtain

$$\underbrace{\frac{\rho\mathcal{U}^2}{\mathcal{P}}}_{I} \left(\partial_{\tilde{t}}\tilde{u} + \tilde{u}\partial_{\tilde{x}}\tilde{u} + \tilde{v}\partial_{\tilde{y}}\tilde{u} + \tilde{w}\partial_{\tilde{z}}\tilde{u}\right) = -\partial_{\tilde{x}}\tilde{p} + \underbrace{\varepsilon^2\,\frac{\mathcal{T}\mathcal{L}}{\mathcal{P}\mathcal{H}}}_{\text{in–plane stress div.}} \left(\partial_{\tilde{x}}\tilde{\tau}_{xx} + \partial_{\tilde{y}}\tilde{\tau}_{xy}\right) + \underbrace{\frac{\mathcal{T}\mathcal{L}}{\mathcal{P}\mathcal{H}}}_{\Lambda}\,\partial_{\tilde{z}}\tilde{\tau}_{xz}. \tag{S36}$$

The prefactors identify three nondimensional groups:

$$I = \frac{\rho\mathcal{U}^2}{\mathcal{P}} \quad (\text{inertia/pressure}), \qquad \Lambda = \frac{\mathcal{T}\mathcal{L}}{\mathcal{P}\mathcal{H}} \quad (\text{vertical shear/pressure}), \qquad \varepsilon = \frac{\mathcal{H}}{\mathcal{L}}.$$

Eq. (S36) shows explicitly that the in–plane stress divergences are $O(\varepsilon^2)$ smaller than the vertical shear term. The typical pressure variation along the interface is set by capillarity and hydrostatic pressure,

$$\mathcal{P} \sim \frac{\gamma \mathcal{H}}{\mathcal{L}^2}\,(1 + Bo), \qquad Bo \equiv \frac{\rho g \mathcal{L}^2}{\gamma},$$

where $Bo$ is the Bond number comparing hydrostatic to capillary pressures. Because in the lubrication geometry $\partial_z u \gg \partial_x u$, the leading strain rate components scale as $D_{xz} \sim \mathcal{U}/\mathcal{H}$, so the typical stress in the film is

$$\mathcal{T} \sim \tau_0 + K \left(\frac{\mathcal{U}}{\mathcal{H}}\right)^n.$$

With these definitions,

$$\Lambda = \frac{\mathcal{T}\mathcal{L}}{\mathcal{P}\mathcal{H}} \sim \frac{\tau_0 + K \left(\dfrac{\mathcal{U}}{\mathcal{H}}\right)^n}{\gamma(1 + Bo)} \frac{\mathcal{L}^3}{\mathcal{H}^2} = \frac{Bi + Ca_n}{1 + Bo}, \tag{S37}$$

where we have introduced the nondimensional groups

$$Bi = \frac{\tau_0 \mathcal{L}^3}{\gamma \mathcal{H}^2}, \qquad Ca_n = \frac{K\,\mathcal{U}^n \mathcal{L}^3}{\gamma \mathcal{H}^{n+2}}, \tag{S38}$$

representing, respectively, the yield and viscous (power-law) stresses relative to capillarity. Choosing $\mathcal{L} = \ell_{cap}$, $\mathcal{H} = h_*$ and $\mathcal{U} = r_{max}\ell_{cap}$, as in the nondimensionalization below, $Bi$ becomes the yield-capillary number $T_0$, while $Ca_n = 1$ by the definition of $\ell_{cap}$, the length at which viscous and capillary stresses balance.

It is convenient to divide Eq. (S36) by $\Lambda$ so that the vertical shear term carries unit prefactor:

$$\frac{I}{\Lambda}(\partial_{\tilde{t}}\tilde{u} + \tilde{u}\partial_{\tilde{x}}\tilde{u} + \tilde{v}\partial_{\tilde{y}}\tilde{u} + \tilde{w}\partial_{\tilde{z}}\tilde{u}) = -\frac{1}{\Lambda}\,\partial_{\tilde{x}}\tilde{p} + \varepsilon^2(\partial_{\tilde{x}}\tilde{\tau}_{xx} + \partial_{\tilde{y}}\tilde{\tau}_{xy}) + \partial_{\tilde{z}}\tilde{\tau}_{xz}. \tag{S39}$$

The coefficient of the inertial term becomes:

$$\frac{I}{\Lambda} = \frac{\rho \mathcal{U}^2/\mathcal{P}}{\mathcal{T}\mathcal{L}/(\mathcal{P}\mathcal{H})} = \frac{\rho \mathcal{U}^2 \mathcal{H}}{\mathcal{T}\mathcal{L}}, \tag{S40}$$

which in the HB–viscous dominated regime ($\mathcal{T} \simeq K(\mathcal{U}/\mathcal{H})^n$) reads:

$$\frac{I}{\Lambda} = \varepsilon\, Re_{HB}, \qquad Re_{HB} \equiv \frac{\rho\,\mathcal{U}^{2-n}\mathcal{H}^n}{K}\;, \tag{S41}$$

where $Re_{HB}$ is a Herschel–Bulkley Reynolds number that reduces to the classical $Re = \rho \mathcal{U}\mathcal{H}/\mu$ for $n = 1$. In the plastic, yield-dominated regime ($\mathcal{T} \simeq \tau_0$), this ratio reads:

$$\frac{I}{\Lambda} = \varepsilon\, Re_{\text{pl}}, \qquad Re_{\text{pl}} \equiv \frac{\rho\,\mathcal{U}^2}{\tau_0}\;. \tag{S42}$$

In the general case:

$$\frac{I}{\Lambda} = \frac{\rho \mathcal{U}^2 \mathcal{H}}{\tau_0 \mathcal{L} + K\mathcal{L}(\mathcal{U}/\mathcal{H})^n} = \varepsilon \frac{\rho \mathcal{U}^2}{\tau_0 + K(\mathcal{U}/\mathcal{H})^n} = \varepsilon\, \frac{Re_{HB}}{1 + \dfrac{\tau_0}{K}\left(\dfrac{\mathcal{H}}{\mathcal{U}}\right)^n} = \varepsilon\, \frac{Re_{\text{pl}}}{1 + \dfrac{K}{\tau_0}\left(\dfrac{\mathcal{U}}{\mathcal{H}}\right)^n}\;, \tag{S43}$$

hence the inertial contribution enters multiplied by a factor $\varepsilon$. At leading order in the lubrication limit ($\varepsilon \ll 1$), inertia and in–plane stress divergences are negligible compared to the vertical shear term. The in–plane momentum balances therefore reduce to

$$\partial_z \tau_{xz} = \partial_x p, \qquad \partial_z \tau_{yz} = \partial_y p, \tag{S44}$$

while the vertical ($z$) component yields the hydrostatic relation

$$\partial_z p = -\,\rho g. \tag{S45}$$

Eqs. (S44)–(S45) constitute the lubrication-order momentum equations for a Herschel–Bulkley film. The leading-order pressure field is therefore $z$–independent (up to hydrostatics), and the shear stresses $\tau_{xz}$ and $\tau_{yz}$ vary linearly with $z$, driven by the horizontal pressure gradients.

##### ***Evolution equation for*** $h$

In the lubrication approximation, with $\nabla$ now denoting the horizontal gradient only, the momentum balances reduce to

$$\partial_z \boldsymbol{\tau}_{\parallel z} = \nabla p, \qquad \partial_z p = -\rho g, \tag{S46}$$

where $\partial_z \boldsymbol{\tau}_{\parallel z}$ collects the shear-stress components acting on planes of constant $z$ and the free–surface normal stress ($p_s = p_{atm} - \gamma \nabla^2 h$) gives a depth–independent in–plane pressure gradient

$$\nabla p = -\gamma \, \nabla(\nabla^2 h) + \rho g \, \nabla h \; . \tag{S47}$$

Integrating $\partial_z \boldsymbol{\tau}_{\parallel z} = \nabla p$ from $z$ to $h$ and using the boundary condition $\boldsymbol{\tau}_{\parallel z}(h) = \mathbf{0}$ yields

$$-\boldsymbol{\tau}_{\parallel z}(z) = (h - z) \, \nabla p. \tag{S48}$$

The material yields where $\|\boldsymbol{\tau}_{\parallel z}\| \geq \tau_0$, i.e. for $h - z \geq \tau_0 / \|\nabla p\|$. Defining the yielded thickness

$$\zeta = \max\left( h - \frac{\tau_0}{\|\nabla p\|}, \, 0 \right),$$

the fluid is yielded for $z \in [0, \zeta]$ and forms an unyielded (plug) layer for $z \in [\zeta, h]$. In the yielded region, the Herschel–Bulkley relation can be written in vector form as

$$\boldsymbol{\tau}_{\parallel z} = \left[ \tau_0 + K \|\partial_z \mathbf{u}_\parallel\|^{\,n} \right] \frac{\partial_z \mathbf{u}_\parallel}{\|\partial_z \mathbf{u}_\parallel\|} \; , \qquad \|\partial_z \mathbf{u}_\parallel\| > 0. \tag{S49}$$

Taking norms in Eq. (S49) gives

$$\|\boldsymbol{\tau}_{\parallel z}\| = \tau_0 + K \|\partial_z \mathbf{u}_\parallel\|^{\,n}.$$

Dividing Eq. (S49) by $\|\boldsymbol{\tau}_{\parallel z}\|$ then yields

$$\frac{\boldsymbol{\tau}_{\parallel z}}{\|\boldsymbol{\tau}_{\parallel z}\|} = \frac{\partial_z \mathbf{u}_\parallel}{\|\partial_z \mathbf{u}_\parallel\|} \; , \qquad \text{(yielded region)}. \tag{S50}$$

Thus the shear stress and shear rate vectors are aligned pointwise. From Eq. (S48), $\boldsymbol{\tau}_{\parallel z}$ points along $-\nabla p$ and, by Eq. (S50), so does $\partial_z \mathbf{u}_\parallel$:

$$\partial_z \mathbf{u}_\parallel(z) = \begin{cases} -\dfrac{\nabla p}{\|\nabla p\|} \left( \dfrac{\|\nabla p\| \, (\zeta - z)}{K} \right)^{1/n} & z \in [0, \zeta] \\[2ex] 0 & z \in [\zeta, h] \end{cases} \tag{S51}$$

At $z = 0$, we apply a Navier slip condition:

$$\mathbf{u}_\parallel(0) = \beta \, \partial_z \mathbf{u}_\parallel(0), \tag{S52}$$

while $\boldsymbol{\tau}_{\parallel z}(h) = \mathbf{0}$ at the free surface. Integrating Eq. (S51) and matching through the plug region yields the depth–integrated flux of Eq. (3):

$$\mathbf{U} = \int_0^h \mathbf{u}_\parallel \, dz = -\frac{1}{K^{1/n}} \frac{n}{n+1} \; \nabla p \, \|\nabla p\|^{\frac{1}{n}-1} \, \zeta^{\frac{1}{n}} \left[ h \left( \zeta + \beta \frac{n+1}{n} \right) - \frac{n}{2n+1} \, \zeta^2 \right]. \tag{S53}$$

#### Governing equations

With $\nabla$ still denoting the horizontal gradient only, the governing equations thus read:

$$\frac{\partial h}{\partial t} = -\nabla \cdot \mathbf{U} + r_{max} \, \frac{c_s}{c_s + k_M} f(h, c_s) \tag{S54}$$

$$\mathbf{U} = -\frac{1}{K^{1/n}} \frac{n}{n+1} \, \nabla p \, \|\nabla p\|^{\frac{1}{n}-1} \zeta^{\frac{1}{n}} \left[ h \left( \zeta + \beta \frac{n+1}{n} \right) - \frac{n}{2n+1} \zeta^2 \right] \tag{S55}$$

$$p = -\gamma \, \nabla^2 h + \rho \, g \, h \tag{S56}$$

$$\zeta = \max \left( h - \frac{\tau_0}{\|\nabla p\|}, 0 \right), \tag{S57}$$

where $K$ is the consistency index, $\gamma$ is the surface tension at the air/colony interface, $\zeta$ is the thickness of the yielded layer (the height of the yield surface above the substrate), $\tau_0$ is the yield stress. These equations are supplemented by the glucose diffusion Eq. (S1) and uptake Eq. (S2), along with no-flux boundary conditions at the plate walls. Tables 1–2 report values used for all parameters, along with their source.

##### Nondimensionalization

To nondimensionalize the governing equations, we first apply the rescalings:

$$
\begin{gathered}
h = h_{gel}\, c_\infty Y H = h_* H, \qquad T = r_{max}\, t, \qquad \beta = B h_*, \qquad \zeta = \mathcal{Z} h_*, \\
c = c_\infty C, \qquad c_s = c_\infty C_{\text{surf}}, \qquad k_M = c_\infty K_M, \\
F(H, C_{\text{surf}}) = f(h_* H,\, c_\infty C_{\text{surf}})/h_*,
\end{gathered}
\tag{S58}
$$

where we used Eq. (S27) to nondimensionalize colony heights. Here, $c_\infty$ is the glucose concentration far away from the colony. Doing so, Eqs. (S54)–(S57) read:

$$
\frac{\partial H}{\partial T} = -\nabla \cdot \mathbf{U}^* + \frac{C_{\text{surf}}}{C_{\text{surf}} + K_M} F(H, C_{\text{surf}}) \tag{S59}
$$

$$
\mathbf{U}^* = -\ell_{cap}^{1+\frac{3}{n}}\, \nabla P^* \, \|\nabla P^*\|^{\frac{1}{n}-1} \frac{n}{n+1} \mathcal{Z}^{\frac{1}{n}} \left[ H \left( \mathcal{Z} + B \frac{n+1}{n} \right) - \frac{n}{2n+1} \mathcal{Z}^2 \right] \tag{S60}
$$

$$
P^* = -\nabla^2 H + \frac{\rho\, g}{\gamma}\, H \tag{S61}
$$

$$
\mathcal{Z} = \max \left( H - \frac{\tau_0}{\gamma h_*^2} \frac{1}{\|\nabla P^*\|}, 0 \right) \tag{S62}
$$

$$
\ell_{cap}^{1+\frac{3}{n}} = \left( \frac{\gamma}{K} \right)^{1/n} \frac{h_*^{1+2/n}}{r_{max}}, \tag{S63}
$$

where gradient and Laplacian operators are calculated with respect to the dimensional horizontal coordinates $\mathbf{x}$. Note that because spatial units are retained in Eqs. (S59)–(S62), $\mathbf{U}^*$ and $P^*$ are not yet nondimensionalized. $\ell_{cap}$ defines a characteristic horizontal length scale for colony spreading, set by the balance of surface tension, Herschel–Bulkley rheology, and biomass growth. We can now nondimensionalize horizontal lengths by rescaling $\mathbf{x} = \ell_{cap} \mathbf{X}$:

$$
\frac{\partial H}{\partial T} = -\boldsymbol{\nabla} \cdot \mathbf{Q} + \frac{C_{\text{surf}}}{C_{\text{surf}} + K_M} F(H, C_{\text{surf}}) \tag{S64}
$$

$$
\mathbf{Q} = -\boldsymbol{\nabla} P \, \|\boldsymbol{\nabla} P\|^{\frac{1}{n}-1} \frac{n}{n+1} \mathcal{Z}^{\frac{1}{n}} \left[ H \left( \mathcal{Z} + B \frac{n+1}{n} \right) - \frac{n}{2n+1} \mathcal{Z}^2 \right] \tag{S65}
$$

$$
P = -\boldsymbol{\nabla}^{\mathbf{2}} H + Bo\, H \tag{S66}
$$

$$
\mathcal{Z} = \max \left( H - \frac{T_0}{\|\boldsymbol{\nabla} P\|}, 0 \right), \tag{S67}
$$

where $Bo = \frac{\rho g \ell_{cap}^2}{\gamma}$ is the Bond number evaluated at length scale $\ell_{cap}$, $\boldsymbol{\nabla}$ is calculated with respect to the nondimensional horizontal coordinates $\mathbf{X} = \mathbf{x}/\ell_{cap}$, and $T_0 = \frac{\tau_0}{h_*^2} \frac{\ell_{cap}^3}{\gamma}$ is the yield-capillary number. In this thin-film colony model, pressure gradients generated by colony curvature produce a characteristic basal shear stress of order $\gamma h_*^2 / \ell_{cap}^3$; $T_0$ therefore measures how large the colony's yield stress is relative to this curvature-driven stress scale.

In the depth-averaged formulation used for our traveling-wave analysis, glucose is described by the single field $C = c/c_\infty$, which replaces $C_{\text{surf}}$, and we adopt the closure $f = h$, i.e. $F = H$ (see Glucose dynamics). Applying the same rescalings to Eq. (S14), the coupled system becomes

$$
\frac{\partial H}{\partial T} = -\boldsymbol{\nabla} \cdot \mathbf{Q} + \frac{C}{C + K_M}\, H, \tag{S68}
$$

$$
\frac{\partial C}{\partial T} = \Delta\, \boldsymbol{\nabla}^2 C - \frac{C}{C + K_M}\, H, \tag{S69}
$$

with $\mathbf{Q}$, $P$ and $\mathcal{Z}$ as in Eqs. (S64)–(S67), and where $\Delta = D/(r_{max}\ell_{cap}^2) = (\ell_{glu}/\ell_{cap})^2$ is the diffusion number, the squared ratio of the glucose diffusion length $\ell_{glu} = \sqrt{D/r_{max}}$ to $\ell_{cap}$. The uptake term carries no prefactor because $h_*/(Y h_{gel} c_\infty) = 1$. These are the equations integrated numerically below.

#### Numerical integration

We solve the coupled dynamics of the colony height $H(X,T)$ and the depth-averaged glucose concentration $C(X,T)$, where in one dimension $\mathbf{X} = X$, by advancing Eqs. (S68)–(S69) forward in time on a fixed uniform grid. The method is explicit and conservative in biomass plus glucose.

**Spatial discretization.** The computational domain $0 \leq X \leq L$ has nondimensional length $L$, chosen large enough for a stationary advancing front to be established. It is divided into uniform cells of width $\delta X$, with ghost layers at both ends. The height $H_i$ and glucose concentration $C_i$ are stored at cell centers, while horizontal fluxes $Q_{i+1/2}$ are stored on staggered faces. Four ghost layers at $X = 0$ enforce symmetry by reflection, and the flux through the symmetry plane is set to zero. At the outer boundary, the last interior value is copied into the ghost layers, which imposes no flux for glucose; for the colony, the domain is chosen large enough that the front never reaches the outer boundary, so that $H = 0$ there and the colony flux through it vanishes.

**Flux computation.** At each face $i + \frac{1}{2}$ we compute the face-averaged height $H_{i+1/2} = \frac{1}{2}(H_i + H_{i+1})$ and the face-normal pressure gradient

$$(\partial_X P)_{i+1/2} = Bo\,\frac{H_{i+1} - H_i}{\delta X} - \frac{H_{i+2} - 3H_{i+1} + 3H_i - H_{i-1}}{\delta X^3}, \tag{S70}$$

which is a second-order approximation to $\partial_X P = Bo\,\partial_X H - \partial_X(\partial_{XX} H)$. The yielded thickness is then

$$\mathcal{Z}_{i+1/2} = \max\left(H_{i+1/2} - \frac{T_0}{\left|(\partial_X P)_{i+1/2}\right|},\ 0\right), \tag{S71}$$

and the Herschel–Bulkley flux on the face is

$$Q_{i+1/2} = -\operatorname{sgn}\big((\partial_X P)_{i+1/2}\big)\,\big(\mathcal{Z}_{i+1/2}\left|(\partial_X P)_{i+1/2}\right|\big)^{1/n}\,\frac{n}{n+1}\left[H_{i+1/2}\left(\mathcal{Z}_{i+1/2} + B\frac{n+1}{n}\right) - \frac{n}{2n+1}\,\mathcal{Z}_{i+1/2}^2\right]. \tag{S72}$$

**Conservative update.** The height equation is updated using the discrete flux divergence

$$(\boldsymbol{\nabla} \cdot \mathbf{Q})_i = \frac{Q_{i+1/2} - Q_{i-1/2}}{\delta X}, \tag{S73}$$

which is conservative by construction. The growth and nutrient equations are then

$$\frac{dH_i}{dT} = -(\boldsymbol{\nabla} \cdot \mathbf{Q})_i + \frac{C_i}{C_i + K_M}\,H_i, \tag{S74}$$

$$\frac{dC_i}{dT} = \Delta\,\frac{C_{i-1} - 2C_i + C_{i+1}}{\delta X^2} - \frac{C_i}{C_i + K_M}\,H_i, \tag{S75}$$

where the same Monod reaction term appears in both equations, ensuring exact conservation of total biomass plus yield-scaled glucose. Both fields are advanced using an explicit Euler step with time step $\delta T = 10^{-6}$.

#### Comparison with diffusion-driven spreading

To illustrate the role of rheology in speed selection, we consider the limiting case in which lateral biomass transport occurs by simple diffusion rather than by pressure-driven flow. Replacing the rheological flux $\mathbf{U}$ in Eq. (2) with a Fickian flux $U = -D_{eff}\,\partial_x h$, with $D_{eff}$ an effective biomass diffusivity, the height equation becomes

$$\frac{\partial h}{\partial t} = D_{eff}\,\frac{\partial^2 h}{\partial x^2} + r_{max}\,\phi(c)\,h, \tag{S76}$$

which, coupled to Eq. (7), constitutes a Fisher–Kolmogorov-type reaction–diffusion system. In the traveling frame $\xi = x - vt$, the traveling-wave solution is a heteroclinic connection in the four-dimensional phase space $(h, h', c, c')$, from the colony-interior state $(h_*, 0, 0, 0)$ to the leading-edge equilibrium $(0, 0, c_\infty, 0)$. Because growth stops when glucose is exhausted, every state $(h, 0, 0, 0)$ is an equilibrium; $h_*$ is selected among them by the conservation law Eq. (S27). At the leading edge, glucose perturbations do not enter the linearized height equation, since they multiply $h = 0$; the height perturbation therefore obeys $-v\,\delta h' = D_{eff}\,\delta h'' + r_{max}\phi(c_\infty)\,\delta h$, with eigenvalues $\lambda_\pm = \left(-v \pm \sqrt{v^2 - 4D_{eff}r_{max}\phi(c_\infty)}\right)/(2D_{eff})$. For the orbit to approach the leading edge monotonically, a necessary condition for a physically admissible, non-negative front profile, these eigenvalues must be real, requiring

$$v \geq 2\sqrt{D_{eff}\, r_{max}\, \phi(c_\infty)}, \tag{S77}$$

which reduces to $v \geq 2\sqrt{D_{eff}\, r_{max}}$ for $k_M \ll c_\infty$. Because $c \leq c_\infty$ everywhere, growth is nowhere faster than at the leading edge, so a front started from localized initial conditions cannot outrun this linear spreading speed; a front that settles into a traveling wave therefore propagates at the minimum speed. The result depends only on $D_{eff}$, $r_{max}$, $k_M$ and the far-field glucose concentration: the volumetric yield $Y$ sets $h_*$ through Eq. (S27) but does not enter the linearization at the leading edge, and therefore does not influence the speed.

By contrast, in the rheologically driven case the front speed is set by a nonlinear flux–growth balance throughout the active zone, and $h_*$ enters explicitly through the mechanical spreading length. This produces qualitatively new dependences on colony material properties and nutrient availability — the $h_*$ exponents $(n+2)/(n+3)$, $(n+2)/(n+1)$, $2/3$, and $2$ derived in the main text — none of which have an analogue in Eq. (S77).
